# The Dynamic and Reconfigurable Architecture of the Nuclear Basket

**DOI:** 10.64898/2026.12.23.776480

**Authors:** Neelesh Soni, Anna T. Tifrea, Trevor van Eeuwen, Christopher Caffalette, Santhosh Kumar Sariki, Sanraj R. Mittal, Kelly R. Molloy, Wenzhu Zhang, Lorena V. Streit, Joshua Hutchings, Shannon M. Barret, Jason H. Brickner, Maxwell L. Neal, Fred D. Mast, Javier Fernandez-Martinez, John D. Aitchison, Brian T. Chait, Ignacia Echeverria, Elizabeth Villa, Andrej Sali, Michael P. Rout

**Author notes:** Correspondence: Michael P. Rout, Andrej Sali, Elizabeth Villa. Biohub, Redwood City, CA, 94063, USA. These authors contributed equally (Neelesh Soni, Anna T. Tifrea, Trevor van Eeuwen, Christopher Caffalette).

## Abstract

The nuclear basket links transport through the Nuclear Pore Complex (NPC) to RNA processing, surveillance, and genome organization. Here, we construct a refined architectural model of the nuclear basket, integrating newly uncovered components and crosslinking data with improved membrane, anchor, and nucleoporin representation into a unified NPC architecture. Structural variability measured by single-NPC cryo-electron tomography reveals deformation modes that could accommodate large cargoes and interactions with other complexes while the basket remains anchored to the scaffold. We identify Cmi7 as an Mlp2-associated microprotein and trace a Pml39-mediated Mlp network extending into the nucleoplasm, expanding the NPC’s predicted interaction landscape. This model also places mRNP-processing factors within a pathway through the basket to the central channel, suggesting spatial coordination of maturation and export. Together, our findings suggest NPCs form a family of dynamically configurable molecular machines built around a conserved structural core, serving as a dynamic molecular crossroads.

## Introduction

The Nuclear Pore Complex (NPC) is among the largest macromolecular assemblies in eukaryotic cells, forming the sole gateway for regulated exchange between the nucleus and cytoplasm. Derived from ancestral membrane-coating systems and conserved across eukaryotes [1], the NPC consists of ∼30 distinct nucleoporins (Nups) assembled as several hundred protein copies into an eightfold-symmetric cylinder. Eight radial spokes form an annular core scaffold consisting of two outer rings, one on the cytoplasmic side (CR) and one on the nuclear side (NR), with an inner ring (IR) between them; these rings collectively surround the central channel running along the NPC’s cylindrical axis through which nucleocytoplasmic transport occurs. In the budding yeast *Saccharomyces cerevisiae* (henceforth yeast), there are at least two NPC isoforms of the core scaffold: a double NR form in which there are two coaxial head-to-tail rings of Y-shaped complexes (one ring proximal, and one distal, with respect to the IR) and a single NR form with only one head-to-tail Y-complex ring [2]. Intrinsically disordered phenylalanine-glycine (FG) repeat regions of multiple Nups project into the central channel, where their interactions with transport factors help establish the dynamic, selective permeability barrier of nuclear transport [3]. The cytoplasmic export platform and the nuclear basket extend respectively from the cytoplasmic and nuclear faces of this core scaffold [4–6].

The nuclear basket comprises eight filaments spaced around the NR, extending into the nucleoplasm and converging at a distal basket ring [7–12]. In yeast, its major components include the paralogous coiled-coil proteins Mlp1 and Mlp2 [13,14] (whose human ortholog is TPR [15]), anchored through Nups including Nup1, Nup60 (both orthologs of NUP153), and Nup2 (the NUP50 ortholog) [16,17]. The basket exhibits substantial flexibility, as demonstrated by rearrangements during messenger ribonucleoprotein (mRNP) export in *Chironomus* [18,19] and reversible opening and closing of the distal basket ring in *Xenopus* [20,21]. The nuclear basket also participates in diverse processes, including termination of Ran-dependent nuclear transport, mRNP export, chromatin organization, DNA repair, transcriptional regulation, and signaling integration [2,14,22–26]. Consistent with these functions, basket abnormalities are associated with human diseases including cancer and neurodegeneration [27–30].

Recent integrative modeling, combining single-particle cryo-electron microscopy (cryo-EM), in-cell cryo-electron tomography (cryo-ET), and crosslinking mass spectrometry (XL-MS), has resolved much of the NPC scaffold architecture [2,31,32]. However, the basket’s structural plasticity and the heterogeneity of its associated complexes have hindered precise characterization of its molecular organization [31,33,34]. Consequently, the mechanical principles allowing extensive conformational rearrangements while maintaining structural integrity and attachment to the NPC scaffold, and how this architecture organizes diverse molecular activities, remain poorly understood.

Here, we determine an integrative model of the yeast nuclear basket that details its elaborate anchoring network to the core scaffold and pore membrane. Per-particle cryo-ET positional variability and cryo-ET-informed normal mode analyses reveal directional flexibility increasing toward the distal basket. Using stabilized affinity proteomics and XL-MS, we further resolve three dynamic basket-associated factors in the refined basket model. Together, our work establishes a blueprint of the dynamic architecture of the nuclear basket, and a foundation for mapping the broader NPC molecular neighborhood and while providing insight on the evolutionary origins and transport functions of the NPC.

## Results

### Cryo-ET and XL-MS Data Yield a Refined Integrative Model of the NPC

To improve understanding of the nuclear basket’s organization, we expanded our previous XL-MS analysis [2] with new data from NPCs affinity-purified via the cytoplasmic export factors Gle1 and Dbp5 (platform components) and the nuclear export factor Crm1, and reanalyzed existing Mlp1 (nuclear basket) and Nup84 (outer ring) datasets [31,35,36]. Together, these analyses identified 769 new NPC crosslinks that, combined with published data, yielded a composite dataset of 3,663 unique NPC crosslinks (**Figure S1A**). Of these, 2,227 crosslinks were in structural components of the NPC, with 1,038 basket-associated crosslinks defining connections within the basket and to neighboring NPC and other components.

In parallel, we extended our subtomogram analysis (STA) of NPCs with a double NR [2] to generate a new in-cell cryo-ET density map (**Figure 1A**). Focused refinements of 5,990 particles from 981 unique NPCs (**Figures S1B-D; Table S1; Methods**) resolved three key densities at 32-33 Å resolution that were absent from our previous map [2]: a connection between the basket strut and the NR that spans adjacent spokes (**Figure 1B**), density extending from the NR into the central channel (**Figure 1B**), and a distinct bilobed cross-section of the basket strut (**Figure 1B, middle**).

**Figure 1:**
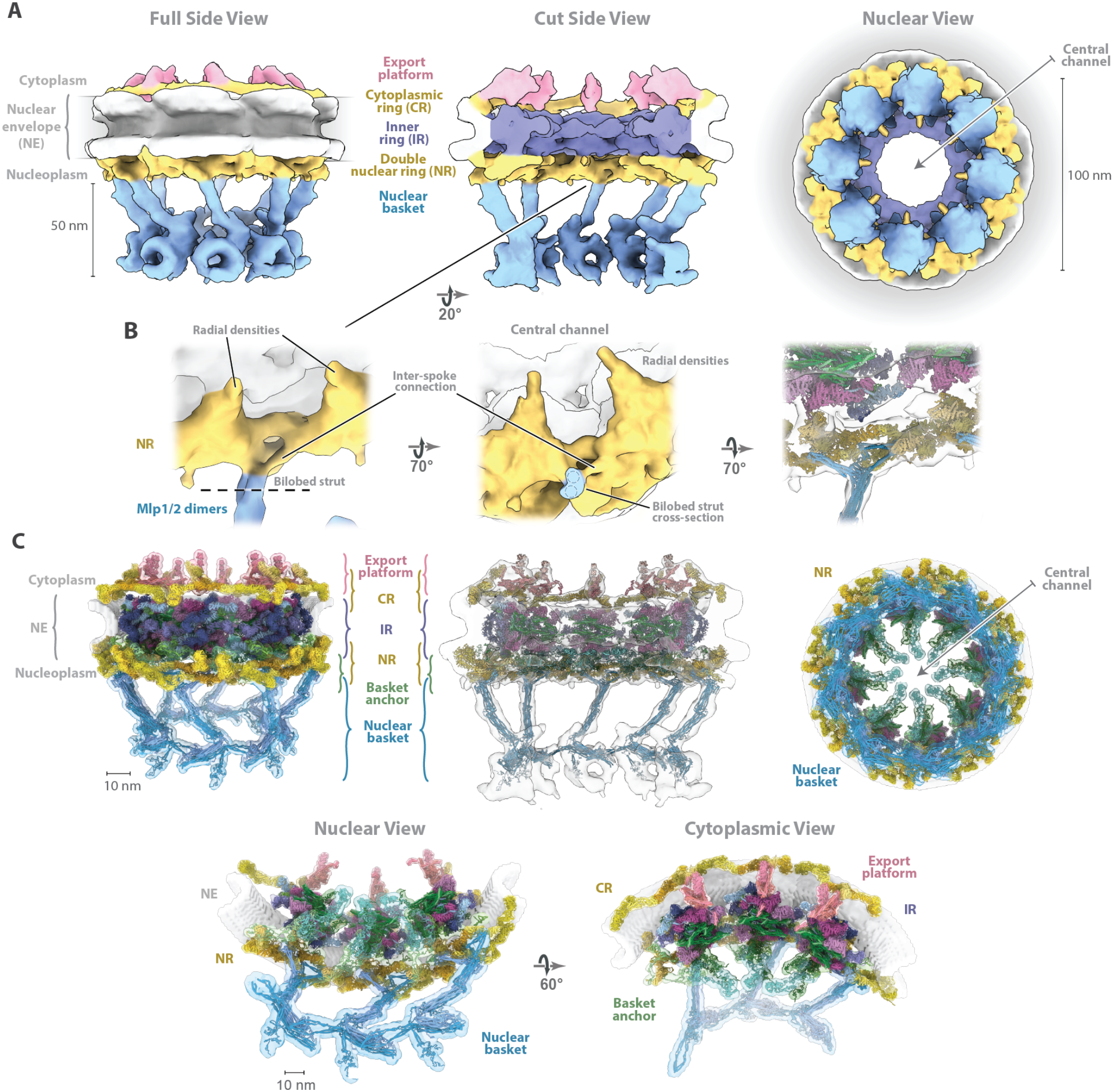
In-cell cryo-ET and XL-MS inform an architectural model of the yeast NPC and its nuclear basket. **(A)** Composite in-cell cryo-ET density maps in a full side view (left), cut side view with five spokes (middle), and nuclear view (right). Cytoplasmic export platform (pink), CR (yellow), IR (purple), NR (yellow), nuclear basket (blue). Scale bars, 50 and 100 nm. **(B)** Insets showing the NR-PB inter-spoke connection, extended density protruding into the central channel, and the bilobed PB density with its cross-section clarifying two coiled-coil dimers per basket strut. Right, integrative model in the cryo-ET map. **(C)** Integrative structural model from in-cell cryo-ET and XL-MS with localization densities and in the cryo-ET map (top middle). Same views as (A) (top row) with defined basket anchor proteins (green) showing protruding FG repeats. Model in nuclear and cytoplasmic views (bottom row). Scale bar, 10 nm.

We then applied our integrative modeling approach [2] to construct a refined model of the yeast NPC and its nuclear basket (**Figure 1C; Tables S1, S2**), incorporating subunit structural models [31,32], COCONUT coiled-coil models [37], AlphaFold predictions [38,39], refined cryo-ET maps, updated crosslinking datasets, coiled-coil propensities, sequence connectivity, excluded-volume, symmetry considerations, and previously published data [2,31,35,40]. The model includes the known basket Nups (Mlp1, Mlp2, Nup1, Nup60, Nup2) and Nup145N, along with NR, IR, CR and cytoplasmic export platform Nups (**Tables S1, S2**). We use Mlp1/2 to denote a coiled-coil homodimer of either Mlp1 or Mlp2, allowing for alternative assignments of the two paralogs within the nuclear basket. We optimized the positions of basket components by stochastic sampling while holding the NR, IR, CR, and export platform fixed as determined by local refinement of our maps [2], accounting for C8 symmetry and cross-spoke density (**Methods; Table S2**). Our input data (**Figures S2A-G; Table S2**) are satisfied by a single cluster of solutions with model precisions of 29.8 Å for basket anchors, 19.0 Å for the proximal basket (PB) and 71.5 Å for the distal basket (DB) (**Table S2**) defined as the average root mean square deviation (RMSD) among good-scoring solutions in the cluster.

### Tetrameric Mlp1/2 Struts Anchor a Connected Basket Network to a Dilatable Double Nuclear Ring

Our integrative model reconciles a large body of data on nuclear basket interaction sites [16,17,41] within a single structural framework (**Table S1; Figure 2**). Importantly, the model clarifies previously ambiguous aspects of basket organization and anchor interactions, most notably at the tetrameric interface of the Mlp1/2 coiled-coil domains and the NR scaffold (**Figure 2A**). In the expanded XL-MS dataset, 80 Mlp1-Mlp1 and 35 Mlp2-Mlp2 crosslinks span overlapping peptide sequences, which cannot arise within a single polypeptide chain. These crosslinks provide unambiguous evidence of intermolecular contacts, consistent with parallel homodimerization of both Mlp1 and Mlp2 (**Figure S2F**). The distinct bilobed density of the PB strut in the refined cryo-ET map (**Figure 1B**) supports an architecture comprising two coiled-coil dimers per strut, clarifying previously uncertain Mlp1/2 stoichiometry within this NPC isoform [2]. Together with the crosslinking data, the bilobed strut density sets the strut stoichiometry in our model: each strut containing two Mlp1/2 homodimers, making up four Mlp protomers in total (**Figures 2A, 2B**), similar to a recent human NPC model with four TPR protomers per strut [42]. Our model suggests ten coiled-coils arranged in six primary segments (Mlp1_71-1126_, Mlp2_52-1087_) followed by a series of shorter, linked coiled-coils (**Figure S2E**) and terminating in disordered C-terminal regions (Mlp1_1686-1875_, Mlp2_1458-1679_) (**Figure 2A**). Mlp1/2 thus form basket struts in extended hairpin-like arrangements with long N- and C-terminal segmented coiled-coil domains joined by central NPC-binding domains (NBDs) at the NR-PB basket anchor interface, with each hairpin forming one lobe of the strut. The struts project into the nucleoplasm, converging at the DB (**Figures 2B, 2C**).

**Figure 2:**
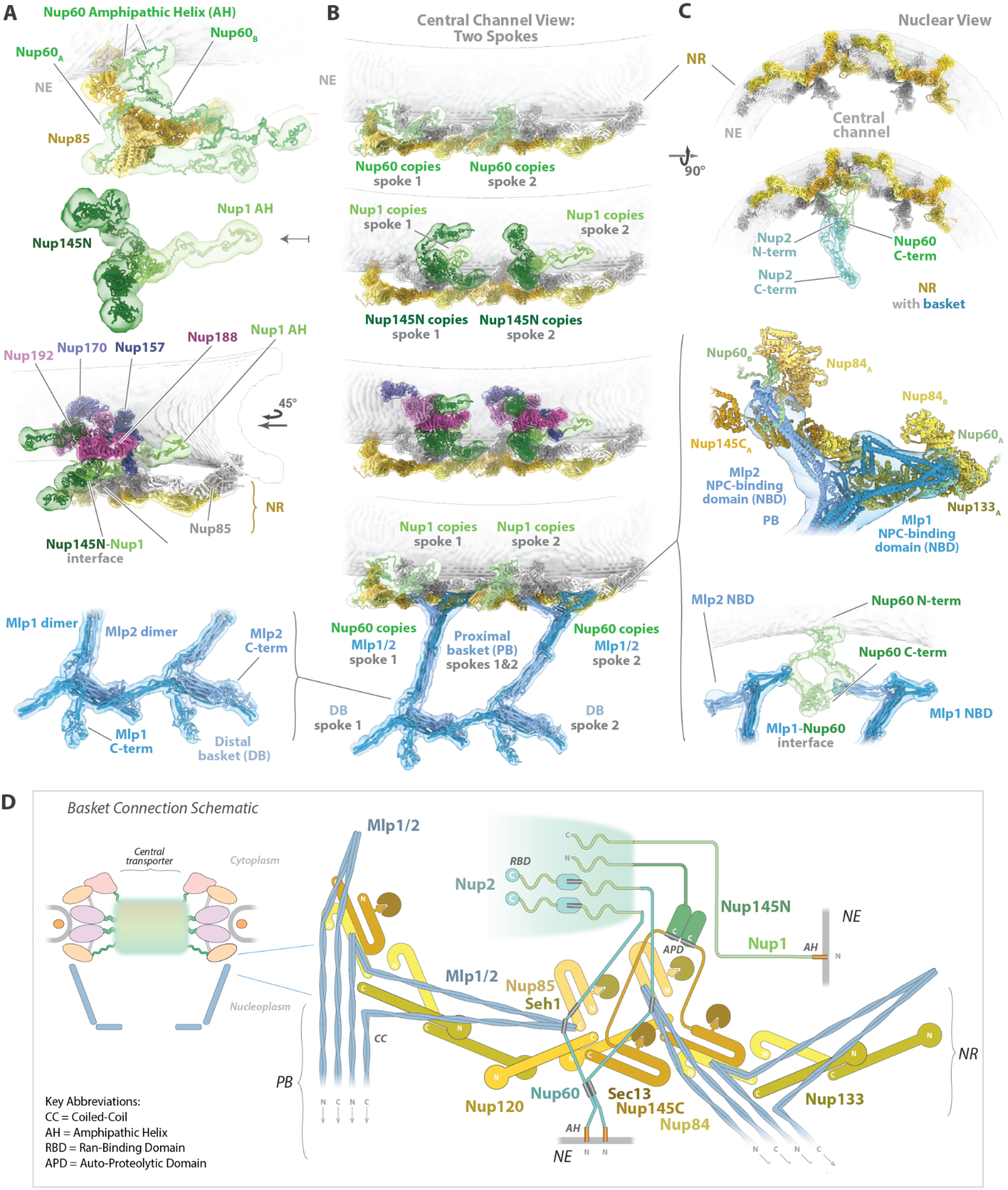
Integrative structural model reveals the complete yeast NPC molecular architecture. **(A)** Close-up views of Nup60 interacting with Nup85 and the NE via its AH, the Nup145N-Nup1 interface near the NR with FG repeats extending toward the central channel, and Mlp1/2 C-terminal (C-term) regions within the DB density. **(B)** Central channel view of two neighboring spokes showing the spatial organization of Nup60, Nup145N, Nup1, and the attachment of Mlp1/2 dimers to the NPC scaffold. **(C)** Nuclear view showing the positioning of Nup2 and Nup60 on the NR, the attachment of the Mlp1/2 dimers to the NR via interactions with the Nup84 complex, and the Mlp1-Nup60 interface. **(D)** Structural schematic of the basket attachment network.

Each Mlp1/2 homodimer anchors the basket to the NR through its NBD, and the two NBDs of a strut make distinct sets of contacts with the Y-complex (**Figure 2C**). Each strut’s coiled-coils reach the NR at Nup84 of the distal Y-complex, where the two homodimers’ NBDs diverge (**Figure 2C**). The NBDs are coiled-coil segments separated by flexible connectors (**Figure S2E**), allowing each to follow its own path across the Y-complex surface. One NBD runs radially inward along distal Nup84 toward the central channel. It then crosses into the neighboring spoke, nestled between proximal Nup84 and the adjacent spoke’s distal Nup85, near Nup133, before folding back to the strut (**Figures 2C, 2D**). This cross-spoke path accounts for the newly resolved density in our cryo-ET map (**Figure S1C**). The other NBD stays within its own spoke, lying across Nup145C and folding back at proximal Nup85 to return to the strut (**Figures 2C, 2D**). Both Mlp1/2 homodimer therefore spans both Y-complex rings, contacting Nup84, Nup85 and Nup145C, with one NBD also linking to the adjacent spokes.

Comparison of in-cell cryo-ET and isolated single-particle NPC structures reveals how the NR accommodates changes in pore diameter while maintaining its overall architecture [2,31,32,35,43]. In isolated NPCs, the pore radius contracts by ∼12 nm relative to in-cell NPCs (**Figure S3A**). Despite this substantial contraction, the central cores of individual Y-complexes remain largely unperturbed (average Nup145C RMSD, 9.7 Å), with only modest positional shifts in the proximal ring (RMSD, 10.2 Å). In contrast, Y-complexes in the distal ring undergo larger rigid-body movements (RMSD, 20.7 Å), particularly at the inter-spoke interfaces (Nup85 RMSD, 32.4 Å). These adjustments appear to preserve contacts between neighboring spokes, allowing the NR to accommodate substantial changes in NPC diameter without disrupting the overall organization (**Figure S3A**).

### Flexible Connectors Converge at the Nuclear Ring and Tether the Basket to the NPC Scaffold

The nuclear basket also comprises a large and dynamic network of flexible proteins including basket Nups (Nup60, Nup2, and Nup1) and Nup145N (**Figure 2D**) that help anchor basket-associated proteins and contribute to the FG network of the central channel. Nup1 and Nup60 are anchored to the nuclear envelope (NE) by their amphipathic helices (AHs: Nup1_105-125_, Nup60_31-45_) near the NPC scaffold [41] (**Figure 2A**). Together with Nup145N and Nup2, these features form an interaction network spanning the nuclear basket, NR, IR, and NE (**Figures 2B, 2D**). Our model once more reconciles seemingly conflicting data: (i) Nup60 binds the Mlp1/2 NBD (Mlp1_382-620_, Mlp2_354-600_) [14,44] (**Table S2**) and is required for Mlp1/2 recruitment [16,45], yet acute Nup60 depletion does not significantly reduce occupancy of assembled baskets [44,46] and (ii) Nup2 deletion does not visibly perturb the basket despite its interactions with Nup60 [16]. Our model explains this robustness: the connectors provide redundant attachments, forming a modular, flexible anchoring network of protein-protein interactions (**Figure 3A**).

**Figure 3:**
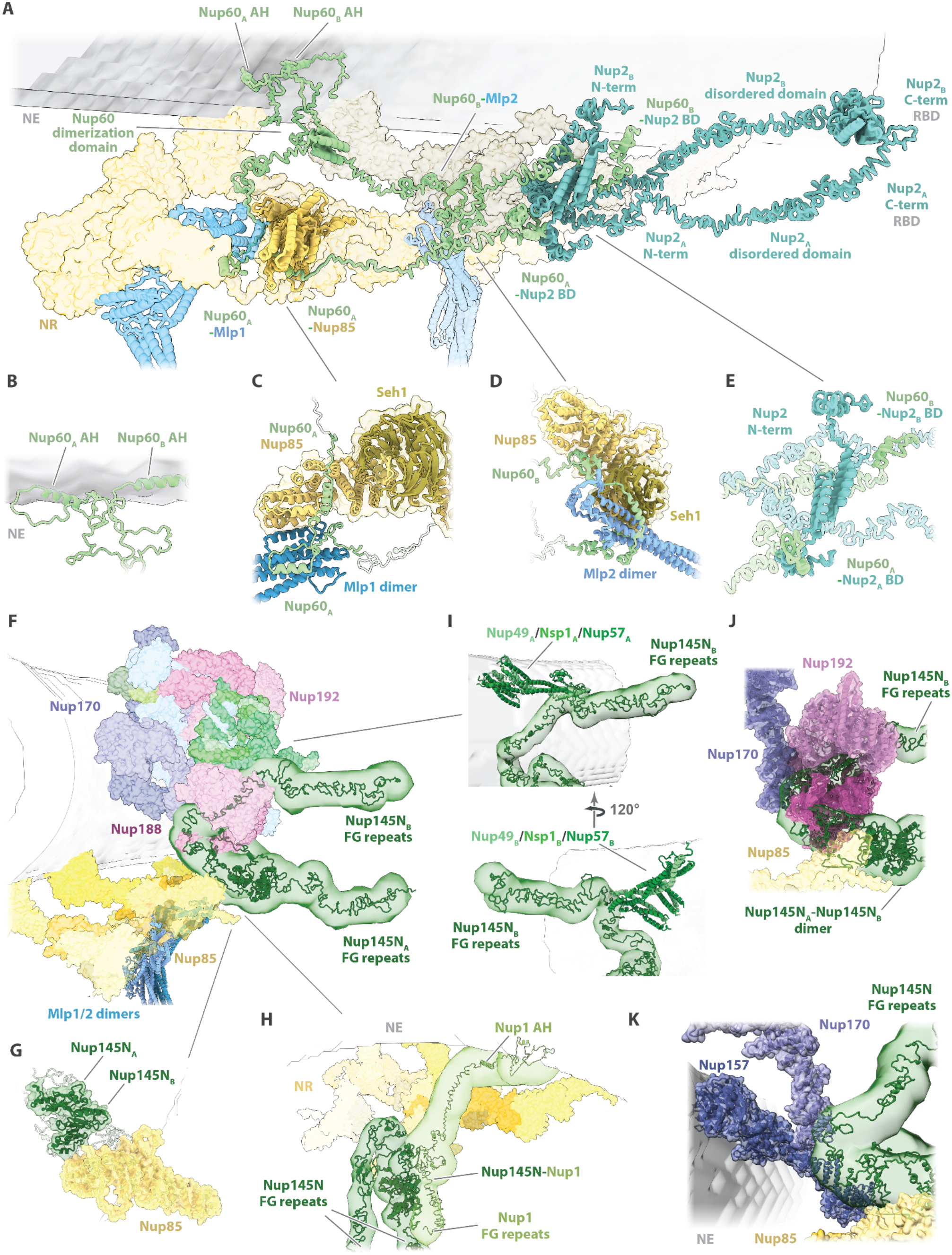
Molecular interactions establish a distributed attachment network connecting the nuclear basket to the NPC scaffold. **(A)** Integrative structural model highlighting the interactions of Nup60 (green) and Nup2 (cyan) with other components including the NR (yellow) and Mlp1/2 dimers (blue). Two copies of Nup60 and Nup2 are shown, including their structured domains, disordered regions, and binding interfaces. **(B)** Nup60 AH interacting with the NE. **(C, D)** Interfaces between Nup60 and the Mlp1/2 dimers, including the association of Nup60 with Nup85 and Seh1. **(E)** Interaction between the Nup60-Nup2 binding domains and the N-terminal regions of Nup2. **(F)** Positioning of two Nup145N copies (green) within the IR scaffold, near Nup170, Nup188, Nup192, and Nup85. **(G)** The Nup145N dimer positioned near Nup85. **(H)** The Nup145N-Nup1 interface near the NE, with their FG repeat regions extending toward the central channel. **(I)** Two views of Nup145N FG repeat regions extending toward the central channel and their proximity to the Nup49/Nsp1/Nup57 complex. **(J, K)** The Nup145N dimer interface and its association with Nup170, Nup157, and Nup85 near the NE.

Two Nup60 copies (Nup60_A,B_) per spoke extend from their AHs (**Figure 3B**) and converge at a dimerization interface (Nup60_117-147_; **Figure S3B**) [2,17,35]. They then diverge, each bridging an Mlp1/2 homodimer with a copy of Nup85 on the distal and proximal rings through Nup60’s short linear motifs (SLiMs) [17] (**Figures 3C, 3D**). Nup60_A,B_ form a cross-spoke connection network: Nup60_A_ links distal Nup85 to the adjacent spoke’s Mlp1/2 and Nup60_B_ links Mlp1/2 to proximal Nup85 within the same spoke (**Figures 3C, 3D**). The C-terminus of Nup60, with a region of degenerate FG repeats, extends into the central channel and at its extreme end (Nup60_520-540_) anchors Nup2, another FG repeat Nup (**Figure 3E**) [16]. Overlapping peptides in our XL-MS data indicate that the structured N-terminal domain of Nup2 (Nup2_85-132_) also dimerizes forming the Nup60-Nup2 anchor site, supported by AlphaFold 3 (AF3) predictions (**Figures S3A, S3C**). The Nup2 FG repeat-containing C-terminus with Ran-binding domain (RBD, Nup2_605-720_) stretches into the middle of the nuclear end of the central channel (**Figure 3A**), consistent with reports that FG domains preferentially extend into the central channel [47,48].

Nup145N is anchored to the NR by binding of its C-terminal autoproteolytic domain (APD, Nup145N_482-605_) to Nup145C [32,49]. Its paralogs Nup100 and Nup116 are mainly cytoplasmic but replace some nuclear Nup145N copies [50]. We therefore mapped Nup100/Nup116 basket and IR crosslinks onto Nup145N (**Methods; Figure S2D**). Additional density nestled between the inner and outer rings and extending into the central channel in our cryo-ET map is consistent with a Nup145N APD dimer (Nup145_A,B_) (**Figure S1D**), which bridges the NR and IR directly above the proximal copy of Nup85 (**Figures 3F, 3G**). Including Nup145N also refines the overall position of Nup1 to the NR-IR junction. Nup1’s N-terminal AH is anchored to the NE near the NR and its FG repeats feed directly into the nuclear base of the central channel alongside those of Nup145N_A_ (**Figure 3H**). Nup145N_B_ alternatively extends into the nucleoplasmic half of the IR, linking Nup188, Nup170 and Nup192, and then emerges between the Nsp1-Nup57-Nup49 complexes, feeding its FG repeats closer to the equatorial center of the central channel (**Figures 3I-K; Figure S3D**). Although fragments of these linkers have been resolved previously [32,33], here we model them as continuous elements for the first time, with the incorporation of Nup145N accommodating 39 of 48 (81%) crosslinking restraints involving Nup188, Nup192, and the basket Nups, including all 30 restraints connecting Nup145N to Nup188 and Nup192.

### Conformational Variability Increases Towards the Distal Basket, Enabling Large-Scale Deformations

NPC models emerging from cryo-EM data (either isolated or in-cell) generally represent averages over populations of particles, yet NPCs *in vivo* are highly plastic, with flexible interfaces between spokes [51,52]. In our cryo-ET data, each subtomogram captures one NPC at the timepoint at which it was cryo-preserved. To quantify NPC conformational variability and infer its flexibility, we returned to this individual-particle data, treating the conformations observed across the population of NPCs as snapshots of an underlying conformational ensemble [43,53–55]. From the ring-specific STA refinements (**Figure S4A**), we took the position of each spoke aligned to the respective averages for the CR, IR, NR, PB and DB (**Figures 4A; Methods**). The data cover all 4,247 NPCs for the CR and IR and two discrete subsets of 3,266 NPCs for the single NR and 981 NPCs for the double NR, PB and DB. For each NPC, we fit a circle to the projected spoke positions to obtain its center and diameter and derived cryo-ET-based deformation heat maps with corresponding per-NPC diameters that show the spatial distribution of spokes on a per-ring basis (**Figure 4B; Methods**). Placing this into the context of the entire NPC using the NR as reference for the PB and DB and the IR as reference for the CR (**Figure 4C**), we measured positional variability, which we decomposed into radial, tangential and axial components (**Figure 4D**).

**Figure 4:**
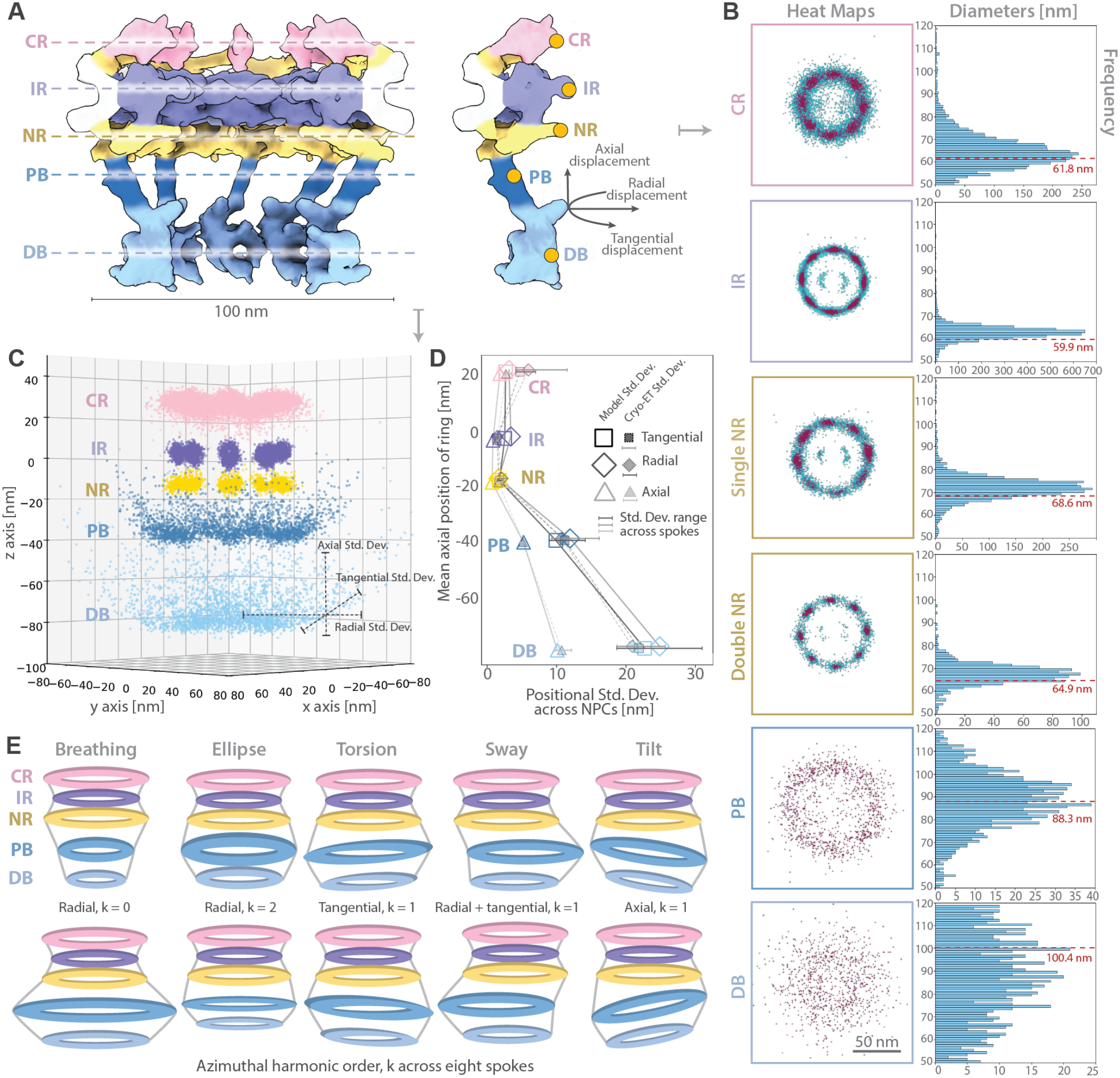
Conformational variability of the NPC increases toward the distal nuclear basket, revealing distinct modes of deformation. **(A)** Cut side view of the NPC cryo-ET map (left) and a single spoke (right), highlighting specific axial positions of the CR (pink, cytoplasmic export platform inclusive), IR (purple), NR (yellow), PB (blue), and DB (light blue) subdomains. Arrows indicate the radial, tangential, and axial directions used to quantify structural variability. Scale bar, 100 nm. **(B)** Top-down views of experimental cryo-ET data spatial distributions for the CR, IR, single NR, double NR, PB, and DB. Corresponding histograms of diameter distributions for each subdomain indicate their mean diameters. Scale bar, 50 nm. **(C)** 3D distributions of subdomain positions along the NPC axis, showing progressively greater structural variability toward the DB. Radial, tangential, and axial standard deviations (Std. Dev.) are illustrated for the DB. **(D)** Quantification of tangential (squares), radial (diamonds), and axial (triangles) positional Std. Dev. across NPCs as a function of the mean axial position of each subdomain. Cryo-ET measurements (filled symbols) with minimum and maximum (horizontal lines), model measurements (hollow symbols). **(E)** Schematic representations of five distinct deformation modes of the NPC and basket.

Our analysis shows that this variability increases steadily from the core scaffold toward the DB (**Figures 4A-D**). The IR is the most constrained (positional standard deviation (St. Dev.), ∼1.4 nm), followed by the NR (∼1.6-2.1 nm) and the CR (∼2.7-5.9 nm). In the basket, radial and tangential St. Dev. reaches ∼11 nm in the PB and ∼22 nm in the DB, while axial St. Dev. is substantially lower; hence we conclude that the DB exhibits considerably greater conformational freedom parallel to the NE than along the transport axis. The double NR has less variable spoke positions, a narrower diameter distribution, and a smaller mean diameter than the single NR (**Figure 4B**). This is consistent with the double NR forming a more stable platform for anchoring the basket to the NPC scaffold.

We then explored how this variability might manifest as a coordinated deformation of the whole NPC. We represented the integrative model as a Cα elastic network, with stiffnesses scaled inversely to the measured positional variances and amplitudes derived from experimental structural variability (**Methods; Table S4**). We examined five deformation modes described by the azimuthal harmonic order, k (**Figure 4E; Figure S4C**). In breathing (radial, k = 0), all eight spokes expand or contract together; in elliptical deformation (radial, k = 2), opposite spokes move outward while the orthogonal spokes move inward; in torsion (tangential, k = 1), all eight spokes twists around the pore axis together; in sway (k = 1), they shift laterally; and in tilt (axial, k = 1), opposite spokes move in opposite axial directions. In all five modeled deformations, the scaffold rings stay constrained while displacement grows toward the DB (**Figure 4C-E; Figure S4C**). These deformations illustrate how the basket could rearrange on a large scale while remaining attached to the scaffold (**Figure S4B; Movie S1**). For example, in the modeled breathing deformation, strain localizes at the Nup60-Mlp1/2 connection, which articulates as a hinge (**Figure S4C**).

### Quantitative Proteomic Analyses Identify Transient Basket Partners

Our previous XL-MS analyses focused mainly on core NPC components and isolated subcomplexes, but the nuclear basket has been reported to interact with a larger number of co-factors [2,31,35,40,56]. To identify such peripheral and transient NPC interactions, we analyzed glutaraldehyde-stabilized NPCs by affinity purification-mass spectrometry (AP-MS), an approach that can help preserve otherwise labile interactions [57]. These preparations enriched not only known NPC components, but also transport factors, TREX-2 components, and proteins including Pml39 and Cmi7 (**Figure 5A; Figure S5A**). Adding these proteins to the XL-MS search space yielded many new crosslinks between the NPC and its peripheral interactors. Using restraints derived from these expanded proteomic and XL-MS datasets, our integrative modeling framework localized the peripheral basket components Pml39 and Cmi7 and the five-subunit TREX-2 complex (Sem1, Thp1, Sac3, Sus1, and Cdc31) on the refined NPC (**Tables S1, S3; Methods**). Pml39 and Cmi7 map to defined regions of the DB, and were placed by AF3-assisted structural modeling (**Methods**). We placed TREX-2 within the context of the complete NPC using integrative modeling, allowing Nup1 and Nup145N to remain flexible during modeling. The resulting models converged into a single cluster with an overall precision of 39.3 Å (**Table S3**).

**Figure 5:**
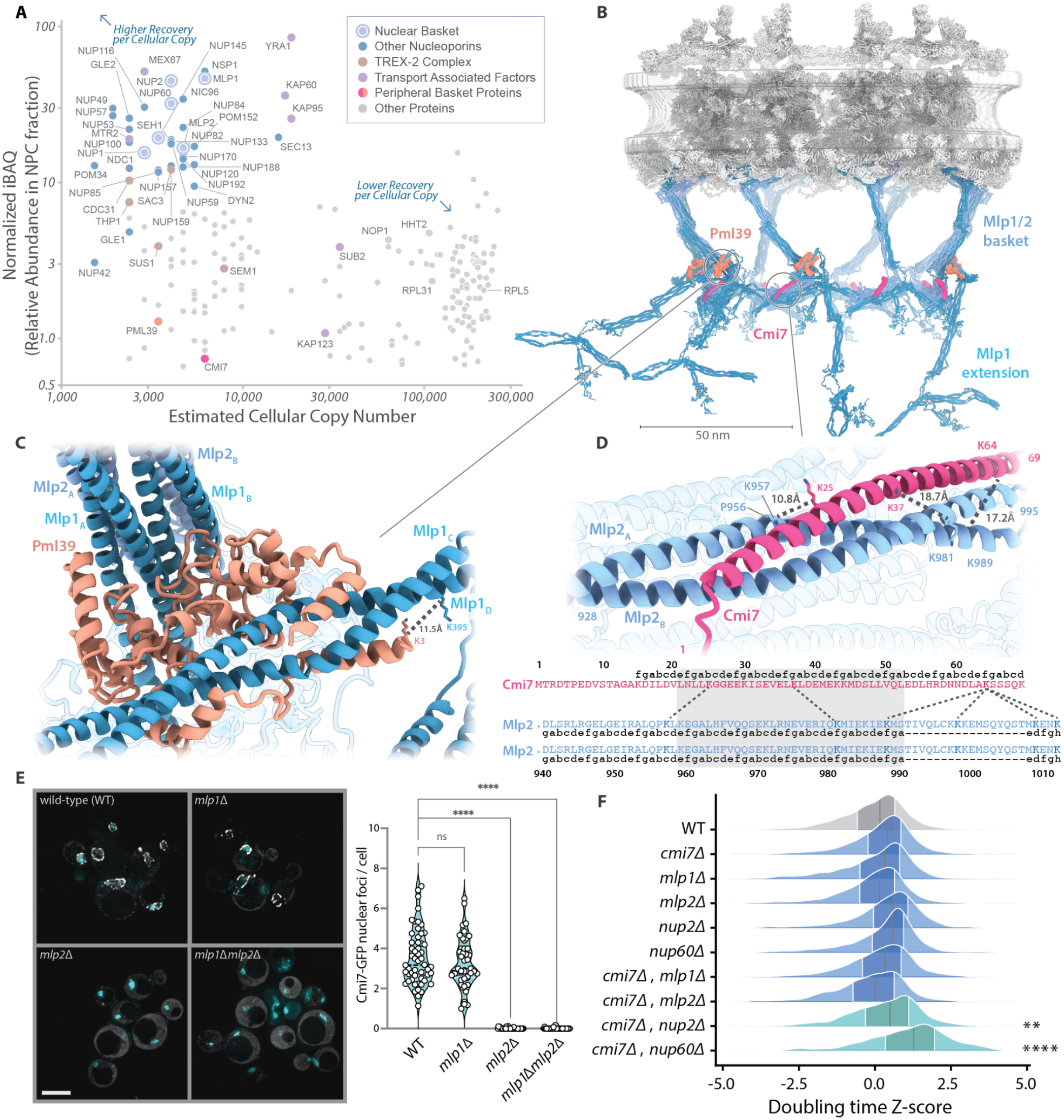
Structural and functional characterization of the peripheral nuclear basket proteins Pml39 and Cmi7. **(A)** Relative abundance of proteins in affinity isolated NPCs plotted as normalized intensity-based absolute quantification (iBAQ) values versus estimated cellular copy numbers. NPC-associated proteins including peripheral basket proteins (Cmi7 and Pml39) co-enrich with NPCs. **(B)** Structural model of Pml39-mediated Mlp1 nuclear extensions and Cmi7 at the DB. Scale bar, 50 nm. **(C)** Pml39 positioned between the coiled-coil regions of two Mlp1/2 dimers with crosslink (Pml39(3)-Mlp1(395)) extending the nuclear basket. **(D)** Cmi7 bound along the coiled-coil region of the Mlp2 dimer, with mapped crosslinks and corresponding distances. Sequence alignment below shows the heptad repeat organization of Mlp2 and the interacting Cmi7 region. **(E)** Cmi7-GFP localization in wild-type (WT), *mlp1Δ, mlp2Δ*, and *mlp1Δmlp2Δ* yeast cells (left). Scale bar, 5 µm. Quantification of Cmi7-GFP nuclear foci per cell (right) shows loss of detectable nuclear foci upon deletion of Mlp2, but not Mlp1. Points, individual cells. Statistical comparisons are indicated (ns, not significant; ****, P < 0.0001). **(F)** Distributions of doubling-time Z-scores for WT and single- and double-deletion strains, highlighting genetic interactions between Cmi7, Nup2, and Nup60. Asterisks indicate strains with doubling times that were significantly different from WT based on GLM-based likelihood ratio tests (LRTs). **: FDR-adjusted P-value between 0.05 and 0.01, ****: FDR-adjusted P-value < 0.001.

### Pml39 is a Bifunctional Adaptor That Recruits Additional Mlp1 Dimers to Extend the Basket

Pml39 has previously been linked to pre-mRNA retention and shown to localize at the nuclear periphery, as an interactor of both Mlp1 and Mlp2 [58]. Pml39 carries two zinc finger domains that interact with the Mlp1/2 N-termini as well as secondary Mlp1/2-binding regions that include flexibly-linked N- and C-terminal α-helices [44,59,60]. AF3-assisted modeling places one surface of the zinc-binding core on the N-terminal coiled-coil of Mlp1, near residues 55-86 at the NPC DB (**Figures 5B, 5C; Tables S1, S3; Methods**). The opposing surface of the zinc-binding core of Pml39, together with its N- and C-terminal α-helices, forms a second binding interface with another Mlp1 homodimer, close to residues 399-454 of Mlp1 and also the kink introduced by Pro419 (**Figure 5C; Figure S5C**). This placement is supported by a Pml39(K3)-Mlp1(K395) crosslink and additional Mlp1 crosslinks (**Figure 5C**). These interactions are consistent with the Mlp1/2-Pml39-Mlp1 and TPR-ZC3HC1-TPR interactions previously proposed [42,44,60– 62] and position Pml39 as a bifunctional adapter between the core Mlp1/2 nuclear basket and an additional Mlp1 homodimer, extending the nuclear basket into the nucleoplasm. By repurposing the Mlp1 NBD that anchors core Mlp1 struts to the NR [14], the same NBD hinges may allow basket extensions to adopt various arrangements (**Figures 5B, 5C; Figure S5B**). Leveraging this flexibility at the Mlp1 NBD hinge, our AF3-assisted modeling approach shows that a subset of Mlp1-Mlp1 and Mlp1-Mlp2 crosslinks obtained from Mlp1-isolated NPCs and previously considered to be “long-range” are more consistent with Pml39-linked Mlp1 basket extension than with the core nuclear basket filament models alone (**Figure S2A; Figure S5B**). This supports our positioning of the Pml39-linked Mlp1 homodimer as a nuclear basket extension.

### Cmi7 is an Mlp2-Specific Microprotein of the Distal Basket

Cmi7 (Cytoplasmic miniprotein 7) is a 7.7 kDa α-helical, 69 amino acid protein proposed to be cytoplasmic, though it has previously been isolated with mRNP transport factors [63,64]. However, our expanded XL-MS dataset provided direct evidence for an interaction between Mlp2 and Cmi7; indeed, we found that Cmi7-GFP localizes in wild-type cells to the nuclear rim with a punctate pattern typical of NPC-associated proteins (**Figure 5E**). AF3-assisted modeling places Cmi7 along the Mlp2 homodimeric coiled-coil in the DB, in agreement with six Cmi7-Mlp2 chemical crosslinks (**Figure 5D; Figure S5D**). This interaction occurs adjacent to a proline-induced kink at Mlp2 Pro956 that exposes hydrophobic core residues, enabling Cmi7 to intercalate as a third α-helix in register with the local coiled-coil heptad repeat, a binding topology closely analogous to that of the Nup60 SLiMs on Mlp1/2 (**Figure 5D**). In agreement with our modeling and the sequence divergence of Mlp1 and Mlp2, Cmi7 NPC localization is specifically dependent on Mlp2: Cmi7-GFP remains at the nuclear rim in *mlp1Δ* cells, whereas this localization is lost in *mlp2Δ* or *mlp1Δmlp2Δ* cells (**Figure 5E**). Thus, Mlp2, but not Mlp1, is required for recruitment of Cmi7 to the nuclear basket. Microproteins are increasingly recognized as small interaction modules capable of regulating much larger protein assemblies [65,66]. Consistent with such a role, deletion of Cmi7 alone causes only a modest change in growth, whereas combined deletion of Cmi7 with either Nup60 or Nup2 significantly increases doubling time (**Figure 5F; Figure S5E; Table S5**). Thus we posit that Cmi7 acts as an Mlp2-specific microprotein of the nuclear basket.

### TREX-2 is a Rapidly Exchanging NPC Partner Docked at the Nuclear Entrance to the Central Channel

The TRanscription-EXport 2 (TREX-2) complex is an essential multiprotein assembly comprising Sac3/GANP, Thp1/PCID2, Sus1/ENY2, Sem1/DSS1, and Cdc31/CENTN2 (yeast/human) that facilitates final mRNP maturation and mRNP transport through the NPC [67–69]. TREX-2 interacts directly with components of the nuclear basket, particularly Nup1 [68] and Nup60 [70], and depletion of the vertebrate Mlp1/2 ortholog TPR decreases NPC-bound TREX-2 [69]. Our glutaraldehyde-stabilized AP-MS analysis revealed clear co-isolation of TREX-2 with the NPC; however, labile transport associated factors also fully (Mex67, Mtr2) or partially (Kap60, Kap95) coenrich with the NPC (**Figure 5A**), leaving open whether TREX-2 is a transient interactor or a more stably associated peripheral component of the NPC. Because the relative distribution of a protein between the NE and nucleoplasm reflects its association with the NPC [13,50,71], we performed comparative proteomic analysis on fractionated nuclei. TREX complex members (Mft1, Thp2, Tho2, Tex1, Hpr1) partitioned primarily into the nucleoplasm, and transport factors (e.g., Kap123, Kap95) retain a substantial nuclear pool while partially enriched with the NE fraction. In contrast, TREX-2 components were preferentially enriched in the NE fraction to a similar degree as core Nups and Pml39 (**Figure 6A**), indicating that TREX-2 is predominantly NPC-associated.

**Figure 6:**
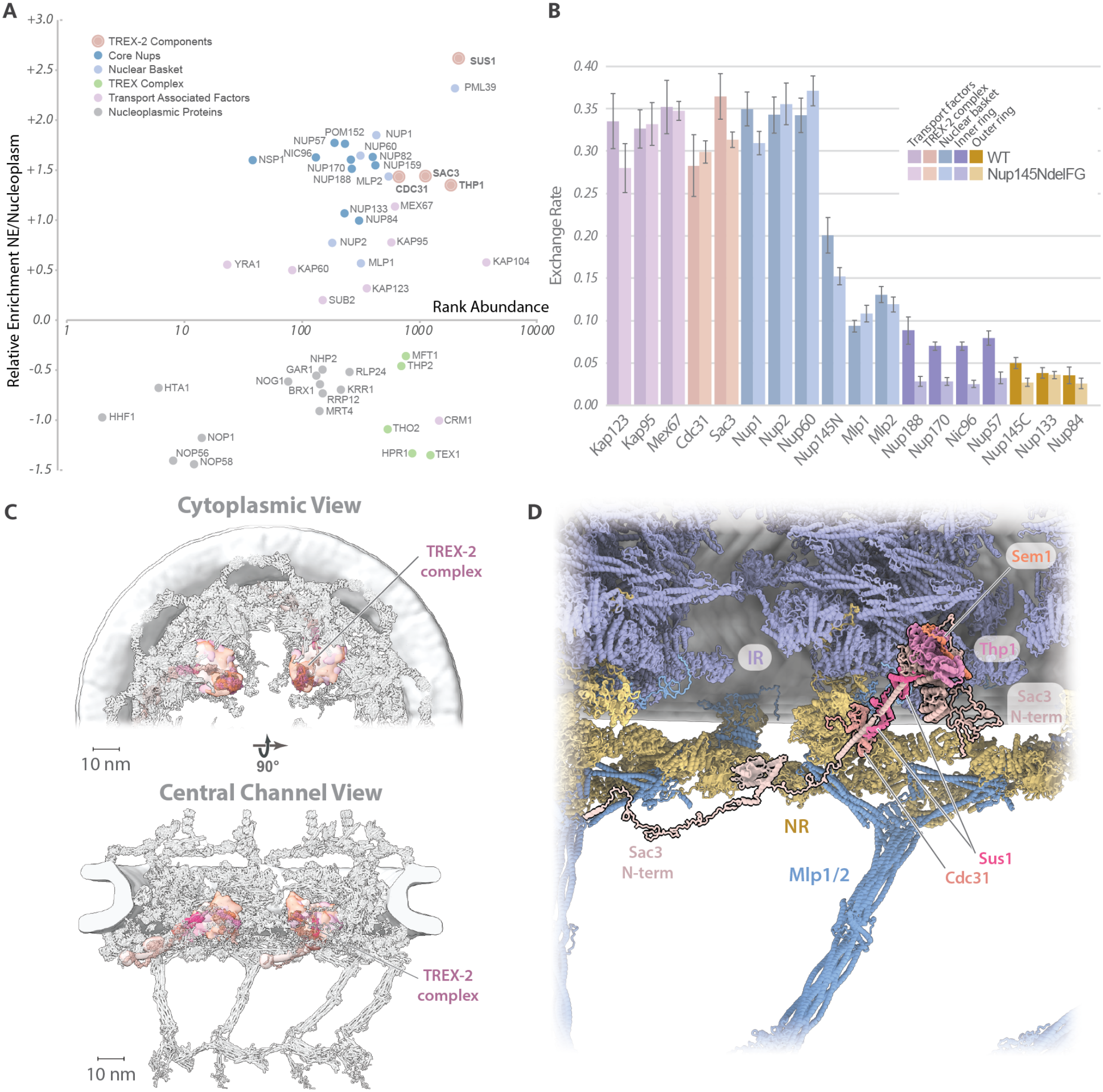
Structural and dynamic characterization of the TREX-2 mRNA export complex associated with the yeast NPC. **(A)** Enrichment of NPC-associated proteins at the NE relative to nucleoplasm, plotted against rank abundance. TREX-2 components Sac3, Thp1, Sus1, and Cdc31 show enrichment at the NE. **(B)** Comparison of protein exchange rates between NPC components, transport factors and TREX-2 complex members in isolated NPCs. Error bars represent ±1 standard error of the exchange rate estimate from each individual time-course fit. **(C)** Integrative structural model in cytoplasmic (top) and central channel (bottom) views localizing TREX-2 at the nuclear side of the NPC near the central channel and the nuclear basket attachment region. Scale bars, 10 nm. **(D)** TREX-2 components Sac3, Thp1, Sus1, Cdc31, and Sem1 are shown relative to the NR, IR, and Mlp1/2 basket struts.

The preferential co-enrichment of TREX-2 with the NPC prompted us to investigate the dynamics of this association. Reanalyzing our exchange rate measurements [72], we compared the exchange rates of TREX-2 components with those of transport factors, basket proteins, and core Nups. This analysis revealed that the TREX-2 components Sac3 and Cdc31 exchange at the NPC as rapidly as the dynamic Nups Nup1, Nup2, and Nup60 (**Figure 6B**). Taken together, these findings support a model in which TREX-2 is a structurally associated but dynamically exchanging component of the NPC, reconciling previous views of TREX-2 as either a stable NPC component or a transient mRNA export factor [73– 75].

Our expanded NPC crosslinking dataset contained 40 crosslinks within the TREX-2 complex and 34 crosslinks between TREX-2 and the NPC (**Tables S1, S3; Figure S6A**), providing a basis for determining the architecture and placement of TREX-2 within the NPC by integrative modeling. The resulting model places TREX-2 at the nuclear entrance to the central channel, between the NR and IR (**Figures 6C, 6D**). The N-terminus of Sac3, with its degenerate FG repeats and tetratricopeptide repeat-like (TPR-like) domain (Sac3_138-536_), localizes to the central channel along with Thp1 and Sem1 [67] (**Figures 6C, 6D**). Sac3 extends toward the NR, where its helical region (Sac3_696-828_) contacts proximal Nup85 (**Figure S6B**), continuing towards distal Nup85 where a C-terminal domain (Sac3_874-1096_) bridges proximal and distal Y-complexes in previously unascribed density [31] (**Figure S6C**). A C-terminal helix (Sac3_1278-1298_) forms a trimeric coiled-coil with Mlp1 NBD, similar to the interactions of Nup60 SLiMs and Cmi7 (**Figure S6E**). Our model also contextualizes previous structural results [68], embedding TREX-2 within the dynamic network of basket Nups connected to Nup1 (**Figure S6D**) though unperturbed by deletion of the FGs on neighboring Nup145N (**Figure 6B**).

## Discussion

Our integrative structure, dynamics, and proteomic analyses provide an architectural blueprint of the nuclear basket and its peripheral partners in the context of the yeast NPC (**Figure 7**).

**Figure 7:**
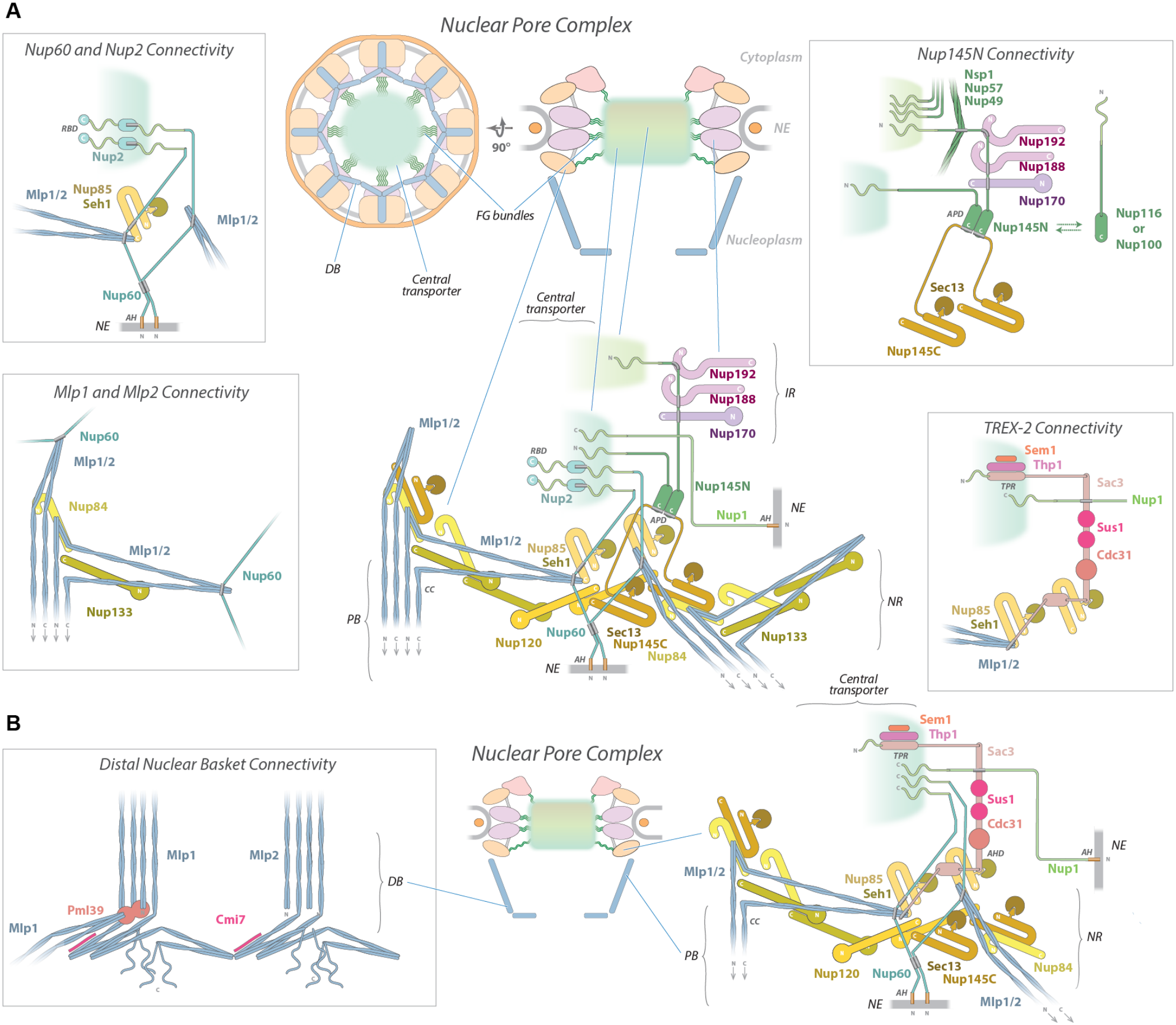
Schematic of the molecular connectivity and organization of the yeast NPC and its nuclear basket. **(A)** Overview of the distributed attachment network connecting the basket to the NPC scaffold. Insets highlight the interactions of Nup60 and Nup2, Nup145N with the IR and central channel, and Mlp1/2 dimers with the NR and basket anchor proteins. **(B)** Expanded schematic showing the organization of the PB and DB, including the association of TREX-2 (Sac3, Thp1, Sus1, Cdc31, and Sem1) near the NR and the peripheral proteins Pml39 and Cmi7 within the DB. Connections by flexible connectors represented as grey segments.

### Basket Nups and FG Repeats Organize the Final Steps of Import

Facilitated protein transport through the NPC is mediated principally by transport factors called karyopherins (Kaps), with the Ran GTPase cycle establishing directionality [76]. In our model, the relative placement of Nup2, Nup60, and Nup1 at the nuclear side of the central channel (**Figures 2, 3**) suggests how the final stages of Kap-mediated import are made efficient. Nup1 and the N-terminus of Nup2 promote cargo release by facilitating the disassembly of Kap-cargo complexes immediately upon the latter entering this nuclear zone of the central channel [47,77–79]. Nup2 can then facilitate the assembly of Kap60 with the export Kap Cse1 and RanGTP for its return to the cytoplasm [80,81]. This architecture also provides a spatial arrangement of FG Nups consistent with a proposed affinity gradient that may augment the directionality of cargo transport [50,82].

Our model places the attachment sites of the intrinsically disordered FG repeat regions of Nup145N and Nup1 in close proximity to each other at the nuclear entrance to the central channel (**Figure 7; Figure S3D**). Similar clustering of FG repeat attachment sites occurs within the Nsp1-Nup57-Nup49 complexes of the IR [31,32,35]. Although our structural data do not resolve the conformational distributions of these disordered regions, Brownian dynamics simulations indicate that clustered anchoring alone can generate an eightfold pattern of varying FG repeat density at the channel periphery [83] (**Figure 7**). We suggest that the spatial organization of FG repeat attachment sites could contribute to the observed angular confinement of individual transport trajectories within the peripheral annulus of the central channel [48,84,85].

### The NPC Couples mRNP Maturation and Export Along a Single Transport Path

Rather than residing at the DB as previously envisioned [86–88], TREX-2 is positioned directly beside the nuclear entrance and projects into the FG repeat milieu of the central channel (**Figures 6C, 7**). The model therefore suggests that mRNP remodeling and transport are spatially coupled rather than occurring at distinct sites. Recently, TREX-2 was shown to be similarly localized in human NPCs, indicating an organization conserved across multiple species [42]. We had previously shown that the export platform and its associated mRNP remodeling factors are positioned immediately over the cytoplasmic side of the central channel [31,35]. The NPC can thus co-organize mRNP processing and transport factors along the path from the nucleoplasm through the central channel into the cytoplasm, acting as an assembly line in which cargoes are remodeled and matured as they pass from one processing site to the next. Our model does not yet fully contextualize the components of the NPC necessary for final mRNP processing on the cytoplasmic side (e.g., Gle2, Gle1, Dbp5), necessitating further investigation to complete our depiction of the mRNP export pathway.

Given Pml39’s role in pre-mRNA retention and its functional links to Yra1 and Nab2 [58], the refined basket model allows us to reconsider the function of Pml39 in mRNP export [44,58,60]. Pml39-mediated recruitment of additional Mlp1 homodimers establishes an indirect role for Pml39 in pre-mRNA retention by extending the basket network beyond the immediate vicinity of individual NPCs, increasing mRNP docking opportunities [89]. Mlp1/2-Pml39 extensions also identify Mlp1/2 proteins detected between NPCs [13,14] as the observed filaments that bridge neighboring nuclear baskets [8,90]. This Mlp1/2-Pml39 network could facilitate the observed lateral mRNP scanning along the inner nuclear membrane before export, increasing an mRNP’s chance of export before it stochastically dissociates and diffuses back into the nucleoplasm [91–93].

### Functional Implications of a Highly Dynamic Basket

Per-ring cryo-ET heat maps reveal a gradient of conformational flexibility within the NPC: the CR and both NR isoforms sample wider diameters and broader spoke positions than the relatively rigid, membrane-proximal IR (**Figures 4B, 4C**). Despite retaining the core Nup contacts required for basket attachment, single NR NPCs exhibit a larger average diameter and greater spoke-position variability than double NR NPCs [2], potentially explaining why a well-defined basket scaffold is resolved only on double NR NPCs. Our normal mode analysis illustrates the structural basis for this conformational flexibility. Hinges at Mlp1/2 NBDs and DB forks, together with expansion-joint-like interfaces, preserve connectivity as ring diameter and basket shape change (**Figure 2D**). Several disordered connectors (e.g., in Nup60, Nup1, and Nup145N) span modeled distances well below their contour lengths, potentially allowing them to accommodate substantial deformation, while entropic forces generated by their extension help maintain the overall architecture of the NPC. Together, these features evoke a molecular “suspension bridge”: a trafficking conduit comprised of rigid elements connected by flexible cables, hinges, and springs that accommodate reversible deformation while preserving structural integrity [35], in accord with previous observations [33,43,94]. This mechanical plasticity could allow the basket (and NPC) to accommodate diverse molecular interactions, facilitate the passage of large cargoes and mRNPs [23], and respond to mechanical stresses from the nucleoplasm [95].

Beyond their mechanical plasticity, most components of the basket exchange rapidly on and off the NPC [72] (**Figure 6**). However, while population measurements show that Mlp1/2 exchange faster than core scaffold Nups [72], fluorescence lifetime measurements show a substantial fraction of Mlp1 co-localizing with the NPC across cell divisions [46]. We propose that these seemingly disparate observations can be reconciled by considering the distinct architectures of the two NPC isoforms [31]: the double NR isoform provides additional Mlp1/2 anchor sites (**Figure 2**) that may stabilize occupancy, while flexible connectors allow the basket to deform without dissociating [16,17] (**Figure 4**). In contrast, the fewer anchor sites in single NR NPCs could permit faster exchange and more variable Mlp1/2 occupancy [35], producing exchange rates that are intermediate between those of fast and slow exchanging Nups (**Figure 6B**) [72]. These isoforms may also reflect NPC maturation: Mlp1/2 assemble late [96], and the second NR may likewise be a late addition. Structural variants of the single NR NPC lacking Mlp1/2 have been observed over the nucleolus [14,23] and in aging [97]. Lack of Mlp1/2 may also reduce steric hindrance, allowing chromatin to contact the IR more readily, as in the case of Nup170’s role in epigenetic regulation [98,99]. Thus, the capacity to remodel both its architecture and molecular composition makes the nuclear basket not merely a flexible scaffold, but a highly adaptable interface that integrates NPC function with the changing demands of the cell.

### Microproteins as Modulators of Nuclear Basket Architecture

The discovery of Cmi7 as an Mlp2-specific binding partner suggests that microproteins can contribute to the architectural and functional diversification of the nuclear basket. The synthetic growth defects observed when deletion of Cmi7 is combined with loss of either Nup60 or Nup2 (**Figure 5F; Figure S5E**) suggest that microprotein-mediated stabilization [65,66] becomes particularly important when basket anchoring is compromised. Given the association of Mlp2 with the spindle pole body [100], the specificity of the Cmi7-Mlp2 interaction also raises the possibility of coordination between nuclear basket organization and cell-cycle-associated processes [66,101]. More broadly, the recruitment of microproteins onto evolutionarily conserved structural motifs may provide an adaptable mechanism for expanding the functional repertoire of the NPC without substantially altering its underlying architecture.

### Trimeric Coiled-Coils Reveal the Evolutionary Roots of the Nuclear Basket

The basket’s flexible anchors reveal a conserved structural motif. In Nup60-Mlp1/2, Pml39-Mlp1, Cmi7-Mlp2, and Sac3-Mlp1 assemblies, an AH inserts its hydrophobic face into a dimeric Mlp coiled-coil, forming a trimeric coiled-coil (**Figure S6E**). Comparable assemblies also occur in the CR Nup82-Nup159-Nsp1 (human Nup88-Nup214-Nup62) and IR Nsp1-Nup57-Nup49 (human Nup62-Nup54-Nup58) complexes [102,103] (**Figure S7**). Their recurrence in Mlp1/2 (human TPR) reinforces our protocoatomer hypothesis, suggesting that coiled-coil assemblies in the IR, cytoplasmic export platform, and nuclear basket arose through duplication and divergence of a common ancestral module; this ancestral module, perhaps comprised of COPI- and COPII-like coat elements, coupled through a flexible connector to a heterotrimeric coiled-coil bundle (**Figure S7**) [1,2,35,102–105]. An early duplication may have generated inner- and outer-ring precursors, whose associated coiled-coil bundles gave rise to the central channel complex, cytoplasmic export platform, and nuclear basket. Further duplications may explain the laterally offset paralogous columns within each NPC spoke and recurring paired coiled-coils [35,102]. The retention of Nsp1 in both IR and CR trimers provides a molecular relic of this evolutionary history, paralleling the retention of the COPII component Sec13 in the NPC Y-complex [104]. Thus, the nuclear basket appears to have repurposed this ancestral trimeric motif as a versatile platform for its functional diversification.

### NPCs as a Family of Dynamically Configurable Molecular Machines

The classical view of nucleocytoplasmic transport distinguishes Nups, the permanent resident components of the NPC, from soluble transport factors and their cargoes that pass through it [50,106]. Our structural model, together with measurements of Nup exchange [72,96,107], shows that this distinction is not absolute: some proteins have relatively short residence times at the NPC, resembling soluble transport factors in their exchange behavior, yet occupy sufficiently well-defined positions to be structurally resolved alongside resident Nups. This finding extends the concept of “mobile Nups,” originally proposed in the characterization of Nup2 [77], to a broader population of dynamically associated NPC components, including Nup1, Nup60, TREX-2, and even Mlp1/2 (**Figure 6B**). As we propose for Mlp1/2, the dynamics of these associations may differ between NPC isoforms. Indeed, we resolve TREX-2 only in the double NR NPC isoform, leaving its association with single NR NPCs, which constitute the majority of the yeast NPC population, an open question.

Our findings suggest that the NPC should no longer be regarded as a single molecular machine with a fixed architecture, but rather as a family of related, dynamically configurable molecular machines built around a conserved structural core. Distinct NPC isoforms coexist within the same yeast nucleus, differing in NR organization and basket composition, while the extensive flexible connections and exchangeable components of the basket permit further structural and compositional variability [31,72,96]. The underlying scaffold can thus retain its architectural integrity even as peripheral components undergo substantial rearrangements or exchange, illustrating a broader principle of macromolecular organization: architectural continuity need not require molecular permanence. This adaptability may allow individual NPCs to accommodate distinct and changing requirements for nucleocytoplasmic transport, mRNP processing and export, chromatin organization, and cell-cycle regulation. From this perspective, NPC heterogeneity is not simply a departure from a canonical structure, but may instead be an intrinsic and functionally important property of NPC organization. The nuclear basket embodies this principle, providing a mechanically compliant, dynamically assembled regulatory platform through which individual NPCs can diversify their functions and respond to changing cellular demands while preserving a conserved, transport-competent core.

### Limitations

Although substantially more complete and precise than our previous characterization [2], our refined basket model has several limitations. First, it describes only double NR NPCs in one condition (981 of 4,247 NPCs; 23%), leaving single NR basket architecture and proposed differences in Mlp1/2 occupancy and exchange unresolved. Second, focused cryo-ET maps reach a ∼32 Å resolution, with model precisions of 19.0 Å (PB) and 71.5 Å (DB), so the model remains architectural. Imposed C8 symmetry cannot establish eightfold arrangements in individual NPCs, and coarse-grained FG regions define their anchoring sites but not their conformations or transport-factor interactions. Third, crosslinks derive from affinity-isolated NPCs, ∼12 nm narrower in radius than in-cell pores [31], with a per-isolation satisfaction of 83.4%. A single-state model cannot accommodate all NPC isoforms. Moreover, using most available restraints for model construction limits independent validation. Fourth, Pml39, Cmi7, and TREX-2 placements rely on limited crosslinks (3, 6, and 74, respectively; 34 linking TREX-2 to the NPC) and predicted interfaces. Pml39 and Cmi7 lack assigned in-cell density, while only a Sac3 helix matches density for TREX-2; their occupancy and Pml39 binding geometry remain uncertain. Finally, structural variability derives from different NPCs and includes localization error. The five deformation classes were imposed on an elastic network calibrated from the same data, rather than independently predicted or validated motions.

## Supporting information

Supplementary Movie 1: Collective motions of the nuclear pore complex and nuclear basket

## Data Availability

Data supporting the findings of this study are available within the article and its Supplementary Information. Cryo-ET reconstructions, integrative models and proteomic datasets generated in this work will be available to reviewers and will be made publicly available following peer review and publication.

## Acknowledgments

We thank the members of the Rout, Sali, Villa, Echeverria, Chait, Aitchison, Fernandez-Martinez and Mast labs for their feedback and support. We thank Mark Field for critical reading of the manuscript. We also thank Dr. Benjamin M. Webb for assistance with computing resources; Dr. Webb is a Nebius Fellow. This work was supported by an NIH P41 GM109824 and NIH R01 GM112108 (to MPR, JDA, BTC, and AS), an NIH NIGMS grant R35GM151256 to IE, an NIH K99 AG103879 (to TvE), an NIH F32 GM153164 (to CC), a Spanish Ministry of Science, Innovation and Universities PID2023-149015NB-I00 grant funded by MCIU/AEI /10.13039/501100011033 / FEDER, UE (to JF-M), an NIH F31 AG087552 (to SRM), an NSF DBI 1920374 and NIH U54 AI170856 (to EV), an NIH R35 GM163550 (to AS), an NIH P41 GM103314 (to BTC) and an NIH R35 GM136419 and NIH R35 GM161279 (to JHB). Additional funding was provided by Seattle Children’s Research Institute (to JDA and FDM) and to AS by NCI U54 CA274502 through the Cancer Cell Map Initiative (CCMI), NIH Common Fund OT2 OD032742 through the Bridge2AI Cell Maps for AI program, and U19 AI135990. The Sali laboratory also acknowledges support from Nebius. EV is an investigator of the Howard Hughes Medical Institute. We acknowledge the use of the University of California, San Diego (UC San Diego) Cryo-EM Facility, which was built and equipped with funds from UC San Diego and an initial gift from the Agouron Institute. We thank the UC San Diego Physics Computing Facility (PCF) for computational support.

## Author Contributions

NS developed the integrative structural modeling approach, associated software, performed model validation, and conducted cryo-ET-informed normal mode analyses. ATT performed cryo-electron tomography, subtomogram analysis, and structural variability analysis with contribution from JH and SMB. TvE performed biochemical characterization, quantitative proteomics, and crosslinking mass spectrometry with contribution from JHB and LVS. CC performed AlphaFold-based structural modeling and manual placement of basket-associated proteins. KM and WZ performed mass spectrometry, and proteomic analyses. SKS, MLN and FDM performed yeast growth phenotyping, localization investigation and statistical analysis with SRM. JF-M contributed to biochemical characterization and proteomics, formal analysis, supervision, funding acquisition, and reviewing & editing the manuscript. IE contributed to integrative structural modeling, software development, formal analysis, and validation. NS, ATT, TvE and CC contributed to investigation, formal analysis, visualization, methodology, and writing: original draft and review & editing. IE, EV, AS, BTC, JDA and MPR contributed to supervision, funding acquisition, and writing: review & editing. NS, ATT, TvE, CC, IE, EV, AS, and MPR conceptualized this work.

## Methods

### Subtomogram analysis

We performed STA on the in-cell *S. cerevisiae* cryo-ET dataset described and published in our previous study [2]. Briefly, tilt series (±45-60°, 3.45 Å/pixel) of cryo-FIB-milled (Aquilos Cryo-FIB Dual-Beam, Thermo Fisher Scientific) yeast cells were acquired on a 300 kV Titan Krios G3 (Thermo Fisher Scientific) using parallel cryo-electron tomography (PACE-tomo) scripts in SerialEM [108]. Motion correction, CTF estimation, and tomogram reconstruction were performed in WARP [109,110], with tilt-series alignment done in AreTomo [111] (**Figure S1B**). NPCs were manually picked from tomograms in IMOD [112] and oriented using Dynamo [113], and subtomograms were extracted in WARP. NPCs were then refined using C8 symmetry, classified to remove bad pores, and the resulting pores were classified into 3,266 single NR NPCs and 981 double NR NPCs in RELION [114]. NPCs were then symmetry-expanded into eight individual spoke positions, classified to remove bad spokes, and spoke particles were refined for each ring and the basket without the use of symmetry, resulting in 1-8 spokes per ring and the basket for each NPC. Only the double NR population, which carries a resolved nuclear basket, was used for additional refinements here.

To improve flexible regions that were previously poorly resolved, we performed focused refinements in RELION on specific regions of interest. Starting from the previously described refinements of the 981 double NR NPCs, the following three regions were refined from 5,990 particles: the junction between the double NR and basket strut, spanning two adjacent spokes to capture the density connecting them; density projecting into the central channel on the double NR; and the basket strut distal to the NR anchoring sites (**Figures S1C, S1D**). Soft masks were generated by segmenting the previous map [2], selecting the desired region in UCSF ChimeraX [115] and then applying a soft edge using the *relion_mask_create* function. Refinements used local angular searches in RELION and a Gaussian prior on the starting Euler angles limiting deviation from the consensus orientations as previously described [2].

Resolution of each focused map was estimated using the gold-standard Fourier shell correlation (FSC) 0.143-cut-off-criterion between independently refined half-maps from post-processing in RELION (**Figures S1C, S1D**) [116]. The focused maps were then assembled into a composite double NR map and combined with previous focused refinement maps of other rings to produce a full double NR NPC map using WARP Frankenmap. This map was then C8 symmetrized using the *relion_image_handler* function to produce the final cryo-ET density map (**Figure 1A**). A full schematic of this workflow is shown in **Figure S1B**, and WARP v1.09 or v1.1.0-beta1 and RELION v3.1.1 were used in all steps.

### Cryo-ET-based deformation heat map generation

For each NPC subdomain (CR, IR, NR, PB, and DB), RELION STAR files from focused refinements were used as input, where each particle represents an individual spoke at a specific level (1-8 spokes per subdomain per NPC, depending on completeness). Coordinates within each STAR file were shifted using the *relion_star_handler* function to the innermost point of each subdomain density towards the central channel (**Figure S4A**). The basket STAR file was used to independently generate shifted STAR files for both the PB and DB. STAR files contained a total of 5,990 particles (from 981 double NR NPCs) for the double NR, PB, and PB, 19,097 particles (from 3,266 single NR NPCs) for the single NR, and a combined total of 25,087 particles (from 4,247 total single and double NR NPCs) for the CR and IR. STAR files were augmented with a conserved NPC identifier (rlnAreaID column) to group particles belonging to the same NPC (with consistent NPC identifiers across all subdomains), and were converted to Dynamo tables using the *warp2dynamo* function for geometry handling. To remove any remaining stray spokes with a robust threshold, a geometry-cleaning step scored each pair of neighboring spokes within the CR of each NPC using their relative orientations and compared these scores to a threshold calibrated from a manually identified “good” NPC; spokes failing neighbor-consistency criteria were removed (typically ∼10-15%; ∼13% in the final pipeline) across all subdomains and the cleaned STAR files were updated accordingly.

To define a robust NPC-centered reference frame for heat mapping, a circle was fit to the 3D spoke coordinates of each NPC using a singular value decomposition (SVD)-based plane fit followed by least-squares circle fitting in 2D: spoke coordinates were mean-centered, the best-fit plane was estimated by SVD, the points were rotated onto the plane (Rodrigues rotation) and projected into 2D, a least-squares circle was fit to obtain center and radius, and the fitted center was transformed back to 3D, yielding the NPC center, radius/diameter, and plane normal. NPC-centered heat maps were generated by processing each subtomogram and NPC independently from the above described STAR files, identifying neighboring spokes for each spoke within a distance cutoff encompassing the entire NPC, computing pairwise translation vectors (and relative orientation), translating these vectors into an NPC-centered coordinate system using the fitted center, and accumulating all re-centered neighbor vectors into a 3D heat map volume for each ring level representing the spatial distribution of particles. 2D slices through these 3D heat maps at the center Z-coordinate were taken for representation, and per-ring diameter histograms were computed from the distribution of per-NPC fitted radii/diameters (**Figure 4B**).

### Integrative structure modeling of the yeast NPC, including the nuclear basket and the TREX-2 complex

Coarse-grained structural models of the yeast NPC, including the nuclear basket and the NPC-associated TREX-2 complex, were computed using integrative modeling based on varied experiment data, physical principles, statistical preferences, and other prior models. The modeling workflow followed those of our previous yeast and mammalian nuclear basket studies [2], consisting of three stages: (1) gathering information; (2) defining model representation, scoring, and structural sampling; and (3) assessing the model. The NPC model includes the CR, IR, double NR, basket components Mlp1 and Mlp2, basket anchors Nup1, Nup2, Nup60, and Nup145N, and peripheral basket components Cmi7 and Pml39. The TREX-2 model was subsequently built onto the refined NPC model. The modeling protocol was scripted using the Python Modeling Interface (PMI) package (version d4ddbfc), a library for modeling macromolecular complex structures, built with our open-source *Integrative Modeling Platform* (IMP) package (version 2.24; https://integrativemodeling.org). Input information, model representation, spatial restraints, sampling parameters, and validation statistics are summarized in **Tables S1-S4** and deposited modeling scripts.

#### Stage 1: Gathering information

The sequences of the NPC, basket, and TREX-2 proteins were obtained from the UniProt database (**Tables S2, S3**). Their stoichiometries were obtained from previous quantitative measurements and structural information (**Tables S2, S3**). Newly acquired NPC XL-MS crosslinks were combined with previously published crosslinks (**Table S1**). The complete experimental dataset contained 3,663 unique NPC crosslinks, of which 2,227 were used for NPC/basket modeling and 74 were used for TREX-2 modeling (**Tables S2, S3**). Additional information included in-cell cryo-ET maps described here; previously determined structural models of the CR, IR, and NR; AlphaFold and other predicted structural models; coiled-coil propensities and heptad-repeat alignments; sequence-based secondary-structure predictions; biochemical interaction and localization data; and the nuclear-envelope geometry derived from the cryo-ET density (**Tables S1-S3**). Physical principles and statistical preferences included sequence connectivity and excluded volume. The complete set of input information and its use in model construction and assessment is summarized in **Tables S1-S3**.

#### Stage 2: Model representation, scoring and structural sampling

Each component was represented in a multiscale fashion to balance the accuracy of the formulation of restraints and the efficiency of structural sampling (**Tables S2, S3**). Structured regions were represented as rigid bodies, whereas intrinsically disordered or structurally unresolved regions were represented as flexible strings of coarse-grained beads. Previously built structural models of the CR, IR, and double NR were fitted into the cryo-ET map and used as a structural scaffold for basket modeling (**Tables S1, S2**). Mlp1 and Mlp2 were represented as separate homodimers containing structured coiled-coil segments connected by flexible regions. AlphaFold predictions, available experimental structures, coiled-coil domain predictions, and COCONUT coiled-coil models with heptad repeat alignments were used to define starting structured regions and starting models of Mlp1, Mlp2, Nup1, Nup2, Nup60, Nup145N, and peripheral components Cmi7 and Pml39. Alternative experimentally determined and AlphaFold 2 (AF2) predicted models of Nup145N interaction modes were used as a set of uncertain binary binding-modes (BBM) (**Tables S1, S2**). An additional set of Nup100/Nup116 crosslinks were mapped onto Nup145N by aligning the sequences of these proteins. The NE was represented by a half-torus fitted to the cryo-ET membrane density. The cryo-ET map was represented as a Gaussian Mixture Model (GMM), with finer representation (resolution) for unassigned basket and basket-anchor densities and a coarser representation of regions already occupied by the fitted NPC scaffold (**Table S2**).

A subset of input information was converted into spatial restraints for scoring alternative models (**Tables S1, S2**). The representation and scoring of TREX-2 followed the same general modeling protocol described above for the NPC and its nuclear basket (**Tables S1, S3**). The refined NPC/basket model used as the scaffold for TREX-2 modeling and the sampled degrees of freedom are summarized in **Table S3**.

Initial positions and orientations of rigid bodies were randomized, except those for the NPC scaffold components. Structural sampling of rigid-body positions and orientations, as well as flexible-bead positions, was performed using the Replica Exchange Gibbs Monte Carlo algorithm (**Tables S2, S3**). For NPC/basket modeling, sampling was performed in four parts (**Table S2**). First, proximal Mlp1 and the basket anchors (Nup1, Nup2, Nup60, and Nup145N) were sampled, followed by distal Mlp1 with Cmi7 and Pml39. The third and fourth parts sampled proximal Mlp1 and Mlp2 with Nup60, and distal Mlp1 and Mlp2 with Cmi7 and Pml39, respectively. TREX-2 was then sampled on the refined NPC/basket model, with only selected regions of Nup1 and Nup60 allowed to move within the scaffold (**Tables S2, S3**).

#### Stage 3: Model assessment

Model validation followed four steps: (i) selection of models for validation, (ii) estimation of sampling precision, (iii) estimation of model precision, and (iv) quantification of the degree to which a model satisfies the information used and not used to compute it (**Tables S2, S3**). Sampling precision, model precision, restraint satisfaction, and agreement with independent information are reported in **Figure S2** and **Tables S2, S3**.

### AF3-assisted structural modeling of basket-associated peripheral factors

Pml39 and Cmi7 were modeled as basket-associated peripheral factors based on the following input information: integrative models, XL-MS data, and AF3 predictions.

Pml39 was localized to the basket DB region by combining the refined integrative model of the yeast NPC nuclear basket with AF3 [39] predictions and XL-MS data. Three independent AF3 predictions (seeds 1538654696, 321432431, 1767175928) each included two copies of the Mlp1 N-terminus (Mlp1 residues 1-130), one copy of full-length Pml39 (Pml39 residues 1-334) and two copies of the Mlp1 NBD (Mlp1 residues 287-584) (**Figure S5C, left**). The top overall model was chosen based on the highest ranking_score among the top models from each of the three predictions. Mlp1 residues 1-130 and 287-584 were selected based on evidence from previous reports [58,59] and our crosslinking data. Pml39_1-334_ was positioned at the DB of the refined nuclear basket integrative model by aligning the AF3 model Mlp1_1-130_ dimer to the corresponding integrative model Mlp1 N-terminal residues. Next, the Mlp1 basket extension was positioned at the DB by aligning residues 287-584 of a new copy of full-length dimeric Mlp1 (residues 1-1875, identical to the refined integrative model Mlp1 dimer) to the corresponding Mlp1 NBD residues in the AF3 model. Lastly, to avoid clashes between the NPC DB and Mlp1 basket extension coiled-coils (Mlp1 residues 1-326, 608-1875) that result from using an identical copy of the integrative model core basket Mlp1 dimer, the Mlp1 basket extension coiled-coils, N-termini, and C-termini (Mlp1 residues 1-326, 608-1875) were treated as a rigid body and rotated about the Mlp1 NBD-coiled-coil flexible hinge region (Mlp1 residues 323-340, 606-627), keeping the Mlp1 NBD (Mlp1 residues 327-607) coordinates fixed (**Figure S5B**). The crosslink distances in **Figure S5B** were determined by making 14 analogous Mlp1 basket extension rotations (as stated above, with no clashes between Mlp1 basket extensions and DB) and recording the distance for each crosslink. The minimum distance for each crosslink was selected from the 14 recorded distances of each crosslink and mapped as a crosslink onto the model (**Figure S5B**). All model transformations and alignments were performed using UCSF ChimeraX [115].

Similarly to Pml39, Cmi7 was also modeled onto the DB region by combining the refined NPC basket model with AF3 predictions [39] and XL-MS data. Prediction was performed on a dimer of full length Mlp2 and Cmi7 (UniProt ID:Q3E7Z5) over three independent seeds (825925014, 1109867384, 191287387) with the top five models of each compared (**Figure S5D**). Mlp2 dimer-Cmi7 prediction localizes Cmi7 to Mlp2 residues 940-1015, consistent with the Cmi7 identified crosslinks (Cmi7(25)-Mlp2(957); Cmi7(37)-Mlp2(981); Cmi7(64)-Mlp2(988); Cmi7(64)-Mlp2(998); Cmi7(64)-Mlp2(1009); Cmi7(64)-Mlp2(1012)). The ipTM for the prediction was low (ipTM = 0.29) though this was not unexpected as ipTM scores the interaction over the entirety of the chains and Cmi7 is quite small relative to Mlp2. Prediction was repeated using Mlp2 residues 940-1015 and full length Cmi7 as described above and the ipTM increased to 0.54. To incorporate Cmi7 into the integrative basket model, the top model of the Mlp2_940-1015_-Cmi7 was superposed to Mlp2 in the DB region using UCSF ChimeraX [115] match function. Crosslinked residue distance in the resulting model was measured from corresponding Cα atoms (**Figure 5**).

### Cryo-ET-informed elastic network modeling of NPC deformation

The refined C8 yeast NPC model (excluding TREX-2) was converted into a Cα elastic network model [117] by extracting the Cα coordinates from the corresponding atomic model. In this network, structured regions were treated as rigid blocks and flexible regions were partitioned into blocks of 3, 10, or 50 residues using the rotation-translation of blocks (RTB) approach [118]. Blocks of 3 residues were used for flexible regions identified based on AF3 pLDDT scores, 10 residues for the distal regions of Mlp1 and Mlp2, and 50 residues for other manually defined flexible regions, balancing precision and computational efficiency. Experimentally determined variability among the individual NPCs was used to modulate the relative mechanical stiffness of different NPC regions and define the amplitudes of five deformation classes: breathing, sway, tilt, elliptical deformation, and torsion. The 100 lowest normal modes were computed from the RTB elastic network Hessian. For each deformation class, cryo-ET-derived spoke displacements were imposed as linear restraints on the Cα elastic network (**Table S4**).

The scoring function for the NPC elastic network model was defined as the regularized harmonic elastic energy of the RTB displacements (**Table S4**). It includes elastic network interactions and restraints on covalent chain continuity, local flexibility, known protein-protein interfaces, ring connectivity, and membrane association (**Table S4**). Additional restraints along the nuclear basket were used to distribute the deformation between the NR, PB, and DB regions. For each deformation class, the scoring function was minimized over the full RTB displacement space after removal of the six global rigid-body degrees of freedom. The optimization was not restricted to a subset of normal modes. The corresponding interpolated configurations were assessed by how well they satisfied the restraints on peptide chain connectivity, protein-protein interfaces, and membrane-associated contacts. Details of the model, scoring function, restraints, interpolation, consistency checks, and assumptions are given in **Table S4**.

### Preparation of nuclei and NEs for quantitative proteomics

*Saccharomyces uvarum* (ATCC 9080) was grown and processed for the isolation of nuclei and highly enriched NEs as previously described [119]. Briefly, nuclei were isolated from 20 liters of culture by sucrose/PVP velocity gradient centrifugation [119] and pelleted in a Beckman 50.2 Ti rotor at 40,000 rpm for 1 hour at 4 °C. The resulting nuclear pellets were resuspended by thorough vortexing at 4 °C for up to 10 minutes in 1 mL of prechilled lysis solution per 100 OD_260_ units of nuclei. The lysis solution contained 10 mM Bis-Tris hydrochlorate (pH 6.50), 20% (v/v) DMSO, 0.1 mM magnesium chloride, 0.002% DNase I-EP (Sigma, DN-EP) and 1% Solution P (2 mg of pepstatin A and 90 mg of PMSF dissolved in 5.0 mL of absolute ethanol). DNase I-EP was prepared in a DNase buffer containing 50 mM Tris chloride (pH 6.8), 10 mM magnesium chloride, 1.0 mM dithiothreitol and 50% glycerol. The tubes were warmed by hand to room temperature (∼25 °C), incubated at this temperature for 5 minutes and then placed on ice. This procedure was performed sequentially for each of the four nuclear pellets.

An equal volume of 2.1 M sucrose/20% Nycodenz in BT/Mg buffer (10 mM Bis-Tris hydrochlorate, pH 6.50, 0.1 mM magnesium chloride) was added to each tube and mixed thoroughly. This solution was prepared by combining 40.0 g of Nycodenz (Accudenz), 20.0 mL of 100 mM Bis-Tris hydrochlorate (pH 6.50) and 20 µL of 1.0 M magnesium, and bringing the volume to ∼50 mL with distilled water. The Nycodenz was dissolved by gentle microwave heating and vigorous stirring. Sucrose (143.77 g) was then added, and the volume was adjusted to just below 200 mL with distilled water. Following dissolution by the same procedure, the solution was cooled and brought to a final volume of 200 mL.

Samples were centrifuged in the same tubes and rotor at 6,000 rpm for 6 minutes at 4 °C. The supernatants were carefully recovered without disturbing the pellets containing dead cells and cell wall debris, and mixed thoroughly with two volumes of 2.1 M sucrose/20% Nycodenz in BT/Mg buffer. The resulting mixture was distributed among three Beckman SW28 tubes (∼13 mL per tube). Each sample was sequentially overlaid with ∼12 mL of 2.00 M sucrose in BT/Mg buffer containing a 1:1,000 dilution of solution P (refractive index = 1.4295) and 12 mL of 1.50 M sucrose in BT/Mg buffer containing a 1:1,000 dilution of solution P (refractive index = 1.4055). Gradients were centrifuged in a Beckman SW28 rotor at 28,000 rpm for 24 hours at 4 °C.

Gradients were fractionated from the top. A faint white band at the top of each gradient, containing a small amount of vesicular material, was completely aspirated (∼6 mL per tube). NEs were recovered from the 1.50 M/2.00 M sucrose interface as a broad, white, slightly flocculent band (∼12 mL per tube). The underlying dense, sharply defined yellowish-white band, containing a small number of NEs, dense cellular debris and dead cell remnants, was collected separately (∼12 mL per tube). The remaining ∼6 mL (2.0 M/S fraction), including a dense brownish-white pellet, was collected as the nucleoplasmic fraction and contained soluble and particulate material derived predominantly from chromatin.

Replicate samples of the nucleoplasmic and NE fractions were precipitated with 90% methanol, solubilized in LDS loading buffer and subjected to limited electrophoresis on Bis-Tris SDS-PAGE gels to generate gel plugs containing the entire protein sample. The gel plugs were subsequently processed for liquid chromatography-mass spectrometry (LC-MS) analysis as previously described [35]. The protein mixtures were digested in-gel with trypsin. The resulting peptides were analyzed by LC-MS/mass spectrometry (MS) using a Orbitrap Fusion Lumos mass spectrometer (Thermo Fisher Scientific) coupled to a EASY-nLC 1000 high-performance liquid chromatography (HPLC) system (Thermo Fisher Scientific) and equipped with a EASY-Spray electrospray ionization source (Thermo Fisher Scientific). Label-free quantification was performed using MaxQuant [120]. Absolute stoichiometries were determined by normalizing the total copy number of Nup192, Nup188, Nup170, Nup159, Nup157, Pom152, Nup133, Nup120, Nup116, Nup100, Nic96, Nup85, Nup84, Nup82, Nup59, Nup57, Nup53, Nup49, Ndc1, Dyn2, Seh1, Sec13, and Pom34 per NPC to 416 copies (16 copies each of Nup192, Nup188, Nup170, Nup159, Nup157, Pom152, Nup133, Nup120, Nup116, Nup100, Nup85, Nup84, Nup82, Nup59, Nup53, Ndc1, Dyn2, Seh1, Sec13, and Pom34, and 32 copies each of Nic96, Nup57, and Nup49).

### Label-free protein quantification

The protein mixtures were digested in-gel with trypsin. The resulting peptides were analyzed by LC-MS/MS using a Thermo Orbitrap Fusion Lumos mass spectrometer coupled to a Thermo EASY-nLC 1000 HPLC system and equipped with a Thermo EASY-Spray electrospray ionization source. Label-free quantification was performed using MaxQuant [120]. Absolute stoichiometries were determined by normalizing the total copy number of Nup192, Nup188, Nup170, Nup159, Nup157, Pom152, Nup133, Nup120, Nup116, Nup100, Nic96, Nup85, Nup84, Nup82, Nup59, Nup57, Nup53, Nup49, Ndc1, Dyn2, Seh1, Sec13, and Pom34 per NPC to 416 copies (16 copies each of Nup192, Nup188, Nup170, Nup159, Nup157, Pom152, Nup133, Nup120, Nup116, Nup100, Nup85, Nup84, Nup82, Nup59, Nup53, Ndc1, Dyn2, Seh1, Sec13, and Pom34, and 32 copies each of Nic96, Nup57, and Nup49)

### Affinity Isolation and Chemical crosslinking of NPCs

Crm1 isolated NPCs were purified as described previously [36] via Crm1-GFP using LaG94-10 α-GFP nanobody conjugated dynabeads [121]. Prior to isolation of NPCs, LaG94-10 nanobody beads were passivated by nutating beads in 5mM NHS-acetate for 30 minutes at room temperature. Passivation was quenched with 50mM ammonium bicarbonate for 20 minutes followed by equilibration with isolation buffer. Isolated Crm1-GFP NPCs were crosslinked on beads with 100 μM disuccinimidyl suberate (DSS) by nutating for 30 minutes at room temperature. Crosslinking was quenched by the addition of 50 mM ammonium bicarbonate and crosslinked NPCs were eluted in elution buffer of 1% sodium dodecyl sulfate, 1 M ammonium hydroxide and 1 mM dithiothreitol. Elution was denatured at 72 °C for 10 minutes and run on a 4-12% gradient NuPAGE gel (Invitrogen). Crosslinking for Mlp1, Nup84, Dbp5 and Gle1 affinity purified NPCs have been previously described [2,31,35].

The high-molecular-weight region of the gel was excised and cut into 26 3 × 3 mm pieces. Two gel pieces were transferred to each tube and destained in acetonitrile/100 mM ammonium bicarbonate (1:2, v/v) at 37 °C with shaking. Following a water wash, gel pieces were reduced with 50 mM tris(2-carboxyethyl)phosphine in 50 mM ammonium bicarbonate at 60 °C for 10 minutes. The reducing solution was removed, and samples were alkylated with 100 mM chloroacetamide in 50 mM ammonium bicarbonate for 60 minutes at room temperature in the dark. Gel pieces were then washed twice sequentially with water and ACN, then 50 mM ammonium bicarbonate, and crushed with a modified pipette tip.

Proteins were digested with 3.25 µg trypsin in 50 mM ammonium bicarbonate containing 0.1% RapiGest (Waters). Trypsin was added in two equal portions, with the first stage of digestion carried out at 37 °C for 4 hours and the second stage overnight.

Following digestion, samples were acidified with formic acid to pH 2. Peptides were extracted by incubation with 5% methanol/0.2% formic acid (v/v) for 10-15 minutes at 37 °C, followed by extraction with acetonitrile for 30 minutes and a final extraction with acetonitrile for 5 minutes. Extracts were pooled and concentrated by vacuum centrifugation to remove acetonitrile. RapiGest was precipitated under acidic conditions and removed by centrifugation at 13,000 rpm for 10 minutes. The clarified peptide extracts were concentrated by vacuum centrifugation.

For high-pH reversed-phase fractionation, peptide samples were resuspended in 0.1% trifluoroacetic acid, adjusted to 3% acetonitrile, and loaded onto pipet tips containing a C18 disk (Empore 2215) and C18 reversed-phase resin (Dr. Maisch r13.aq.0001 ReproSil-Pur 120 C18-AQ 3 µm). Tips were conditioned with acetonitrile and equilibrated with 0.1% trifluoroacetic acid. Samples were loaded twice to maximize peptide binding, followed by three washes with water. Peptides were fractionated by stepwise elution using 10 mM ammonium hydroxide containing increasing concentrations of acetonitrile (6%, 9%, 12%, 15%, 18%, 22%, and 40%), yielding seven fractions. Fractions were dried by vacuum centrifugation.

### LC-MS/MS Analysis and Crosslinked Peptide Identification

Peptide fractions were resuspended in 5% methanol/0.2% formic acid (v/v) and loaded onto an EASY-Spray column (Thermo Fisher Scientific, ES900, 15 cm × 75 µm inner diameter, PepMap C18, 3 µm) using an EASY-nLC 1200 system (Thermo Fisher Scientific). The column was maintained at 35 °C, and peptides were separated at a flow rate of 300 nL/min using a 120 minute gradient of mobile phase B (0.1% formic acid in 95% acetonitrile) against mobile phase A (0.1% formic acid in water): 3-6% B over 6 minutes, 6-34% B over 97 minutes, 34-100% B over 12 minutes, followed by 5 minutes at 100% B.

Eluting peptides were analyzed using an Orbitrap Fusion Lumos mass spectrometer (Thermo Fisher Scientific) operated in positive-ion, data-dependent acquisition mode with a spray voltage of 1.8 kV and an ion transfer tube temperature of 275 °C. Full MS spectra were acquired in the Orbitrap at a resolution of 120,000 over an m/z range of 350-1500, with an automatic gain control (AGC) target of 4 × 10^5^ and a maximum injection time of 1000 milliseconds. Internal mass calibration was performed using a lock mass of m/z 371.10123. Precursor ions with charge states of 4-8 were selected for fragmentation in 5 second data-dependent acquisition cycles, prioritizing the most intense precursors. Selected ions were isolated in the quadrupole with a 1.4 m/z isolation window and fragmented by higher-energy collisional dissociation (HCD) at a normalized collision energy of 28%. MS/MS spectra were acquired in the Orbitrap at a resolution of 50,000, with an AGC target of 5 × 10^4^ and a maximum injection time of 800 milliseconds. Dynamic exclusion was enabled for 20 seconds after a single selection, with a mass tolerance of ±10 ppm and isotopic exclusion enabled.

Raw MS data were searched using pLink 2. The FASTA database consisted of the most abundant proteins identified in a Crm1 affinity purification performed to characterize Crm1-interacting proteins. FASTA database determined from top 150 scoring proteins in AP-MS was generated for reanalyzing previously published crosslinking experiments. Carbamidomethylation of cysteine was specified as a fixed modification and oxidation of methionine as a variable modification. Initial crosslinked peptide identifications were filtered at a 5% false discovery rate (FDR) using a target-decoy strategy. Assigned MS/MS spectra were manually inspected to verify the quality of peptide identifications.

### Exchange-rate determination and estimation of standard errors

Exchange rates for Nups and associated proteins were determined from previously published stable isotope labeling by amino acids in cell culture (SILAC) time-course experiments performed in WT *Saccharomyces cerevisiae* and a *Nup145NΔFG* mutant strain lacking the FG repeat region of Nup145N [72]. These experiments measured the incorporation of light-labeled proteins into affinity-purified NPCs following a switch from heavy to light labeling. The original MS data were deposited in Zenodo (record 4062150).

### Live-Cell Fluorescence Microscopy

Unless otherwise mentioned, all *Saccharomyces cerevisiae* strains used in this study were derived from the S288C genetic background and are listed in **Table S6**. Cells were grown either in rich YPD medium (1% yeast extract, 2% peptone, 2% glucose) or in synthetic complete medium supplemented with 2% glucose. All experimental procedures were carried out at 30 °C.

*Saccharomyces cerevisiae* strains expressing Cmi7-GFP under its native promoter were grown at 30 °C in complete synthetic media (CSM) supplemented with appropriate amino acids to mid-log phase (OD^600^ approx. 0.6). Cells were harvested by brief centrifugation at 3,000 × g and washed once with fresh CSM medium. To visualize the nucleus, cells were harvested by centrifugation at 3,000 × g for 2 minutes and resuspended again in fresh CSM media containing 1 µg/mL 4’,6-diamidino-2-phenylindole (DAPI) for 10 minutes at room temperature in the dark. Following incubation, cells were washed twice with sterile water to remove excess dye and resuspended in CSM media. After washing the cells, a slide was prepared as described previously [122], and images were acquired. Images were acquired on a DeltaVision Elite high-resolution microscope (GE Healthcare) equipped with a 100 × 1.4 numerical aperture (NA) objective lens. GFP was excited at 488 nm (emission 500-550 nm), and DAPI was excited at 405 nm (emission 420-470 nm). Optical z-sections were acquired at 0.2 µm intervals across the entire volume of the cell. Acquired images were deconvolved using Huygens Software. Image processing and co-localization analysis of the Cmi7-GFP nuclear rim signal relative to the DAPI-stained nucleoplasm were performed using Imaris. To quantify localization defects, at least 150 cells per genotype were scored across three independent biological replicates.

### ODELAY analysis

Growth kinetics of WT, *cmi7Δ*, and NPC basket mutant strains of *Saccharomyces cerevisiae* were assessed using an adapted ODELAY-based assay, with modifications to previously established protocols [123,124]. Yeast cultures were grown in YPD medium to logarithmic phase, and cell suspensions were adjusted to an OD_600_ of 0.1. Using a Hydra liquid-handling instrument, 1 µL of each normalized culture was spotted onto glass-supported YPD agar plates.

Time-lapse imaging was performed using an ImageXPress PICO microscope equipped with a 4 × NA 0.13 objective (Molecular Devices), with images acquired at 15 minute intervals over 24 hours. Sequential images were processed and analyzed using image-analysis software based on previously described ODELAY analytical approaches [98,123,124]. Briefly, the expansion of individual yeast microcolonies was quantified across successive time points, and corresponding growth trajectories were generated. These trajectories were used to determine growth-kinetic parameters, including doubling time. On average, we obtained 1,189 microcolony doubling times for each tested strain (range: 968-1,406) that were used in downstream statistical analyses.

We performed a generalized linear model-based analysis to identify mutant strains with doubling times that differed significantly from WT. For each mutant strain, we fit a mixed-effects model to doubling times pooled from that strain and the WT strain. Doubling times were fit using the following design formula:

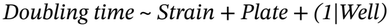

We then performed a likelihood ratio test (LRT) comparing this model to one that omits the *Strain* term. Raw *p*-values from these tests were corrected for multiple comparisons using the Bonferroni method, and we considered mutant strains with corrected *p*-values below 0.05 as differing significantly from WT in their doubling times (**Table S5**).

