## Supplementary Information for "The Dynamic and Reconfigurable Architecture of the Nuclear Basket"

bioRxiv

*Corresponding authors: Michael P. Rout (rout@rockefeller.edu), Andrej Sali (sali@salilab.org), Elizabeth Villa (evilla@ucsd.edu)


#### Supplementary Figures S1–S7

#### Supplementary Movie 1

#### Supplementary Tables S1–S6

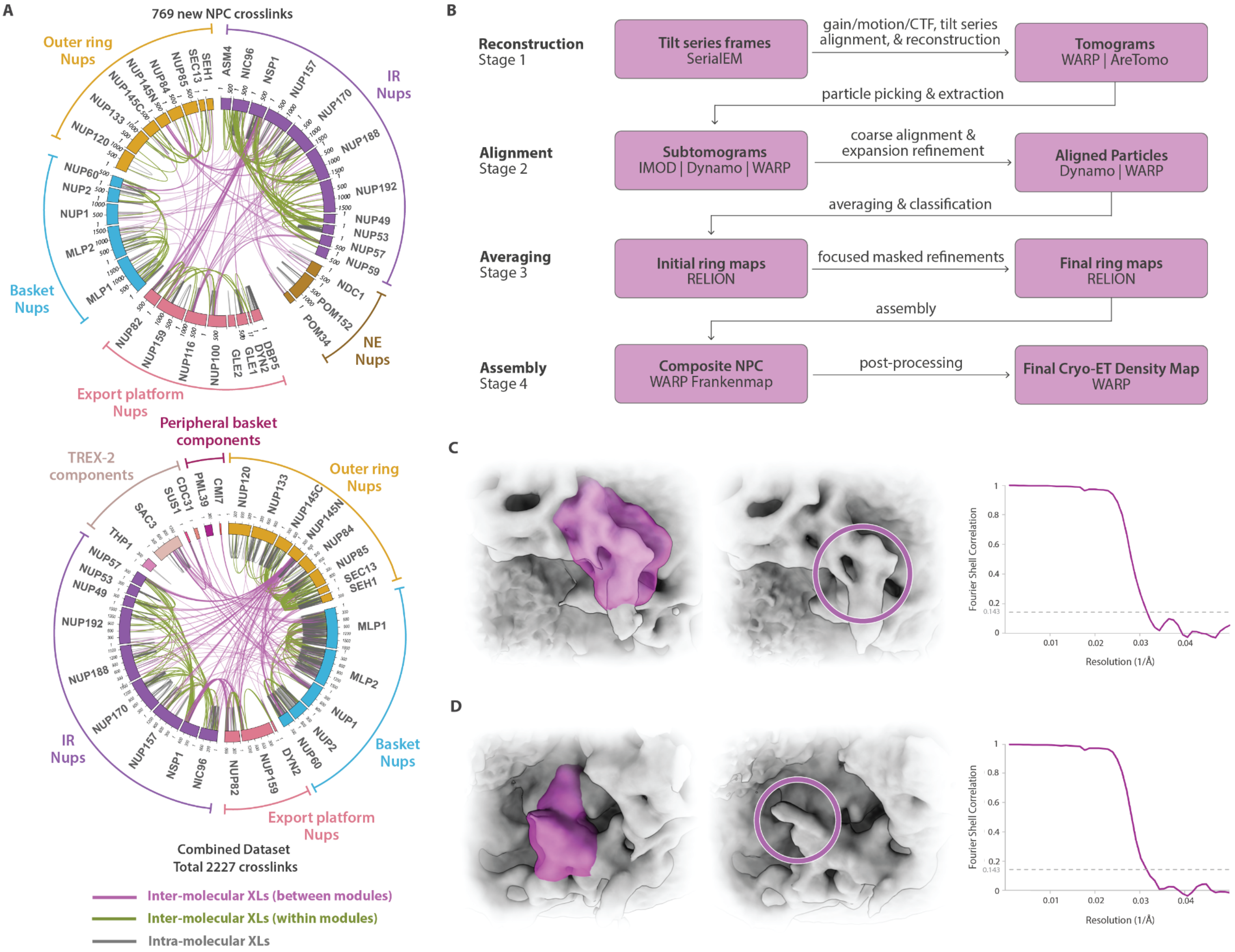


**Figure S1: Chemical XL-MS and in-cell cryo-ET STA provide structural information for modeling the yeast NPC and its nuclear basket.**
**(A)** Circular representations of XL-MS datasets showing 769 novel NPC crosslinks (top) contributing to a combined dataset of 2,227 NPC crosslinks (bottom). The crosslinks that do not have structural representations or are within residues in the export machinery were excluded. A total of 1,967 were modeled, of those 1,038 are basket-associated crosslinks. Nups are grouped by NPC module, with residue positions indicated along each sequence. Inter-molecular crosslinks between modules (magenta), intra-molecular crosslinks within modules (green), and intra-molecular crosslinks (gray) are shown. **(B)** Four-stage cryo-ET STA processing workflow consisting of tomogram reconstruction, subtomogram alignment, subtomogram averaging and focused refinements, and assembly of the final composite NPC density map. Software used at each stage is indicated. Stages 3 and 4 were performed for new STA with 5,990 particles (individual spoke positions) from 981 unique double NR NPCs. **(C, D)** Focused masked refinements of the double NR, with the masks overlaid on individual ring density maps highlighted in magenta (left) and resulting refined densities shown in gray (middle). Purple circles indicate structural features resolved by each focused refinement. FSC curves (right) show post-processing resolution estimates using the 0.143 criterion.

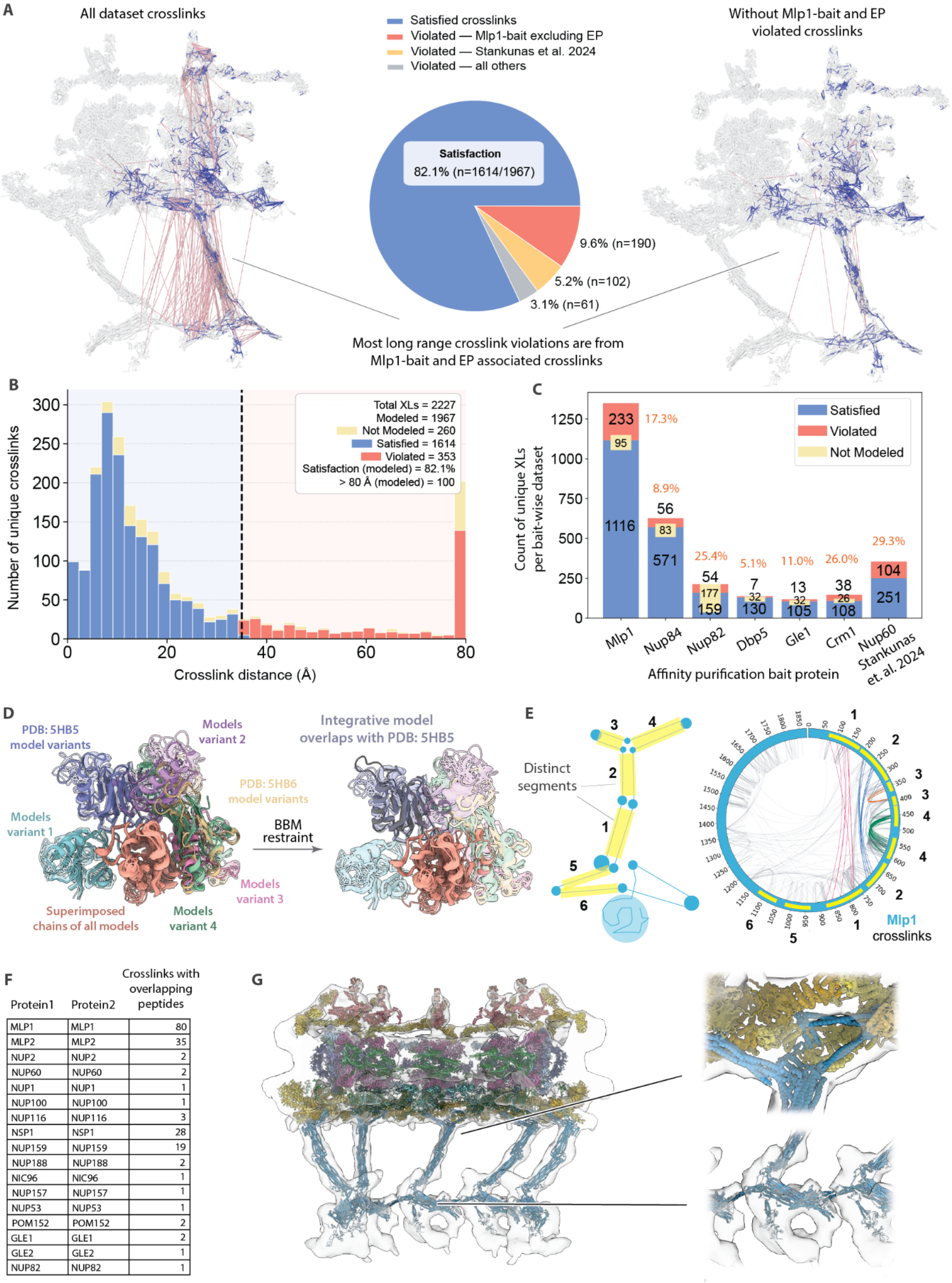



| Protein1 | Protein2 | Crosslinks with overlapping peptides |
| --- | --- | --- |
| MLP1 | MLP1 | 80 |
| MLP2 | MLP2 | 35 |
| NUP2 | NUP2 | 2 |
| NUP60 | NUP60 | 2 |
| NUP1 | NUP1 | 1 |
| NUP100 | NUP100 | 1 |
| NUP116 | NUP116 | 3 |
| NSP1 | NSP1 | 28 |
| NUP159 | NUP159 | 19 |
| NUP188 | NUP188 | 2 |
| NIC96 | NIC96 | 1 |
| NUP157 | NUP157 | 1 |
| NUP53 | NUP53 | 1 |
| POM152 | POM152 | 2 |
| GLE1 | GLE1 | 2 |
| GLE2 | GLE2 | 1 |
| NUP82 | NUP82 | 1 |

**Figure S2: Validation of the integrative yeast NPC and nuclear basket model.**
**(A)** Spatial mapping of satisfied and violated crosslinks onto the integrative model before (left) and after (right) excluding violations associated with Mlp1 and the export platform affinity purification derived datasets. The pie chart (middle) summarizes crosslink satisfaction and the distribution of violations across categories. **(B)** Distribution of crosslink distances using a 35 Å satisfaction cutoff (dashed line). Of 2,227 unique crosslinks, 1,967 were modeled and 1,614 of those (82.1%) are satisfied and 353 (17.9%) are violated. **(C)** Crosslink satisfaction across datasets obtained using different affinity purification baits. Some crosslinks appear across multiple affinity purification datasets and are evaluated independently for their satisfaction. **(D)** All six models of Nup145N dimer superimposed via one chain. The integrative model with BBM restraint is in agreement with an input ensemble configuration from PDB: 5HB5. **(E)** Schematic representation of six distinct Mlp1 segments (yellow highlight) and their mapping onto the circular crosslink plot. **(F)** Number of crosslinks involving overlapping peptides within individual proteins. **(G)** Cut side view of the integrative structural model fit into the in-cell cryo-ET map with insets showing the attachment of the Mlp1/2 dimers to the NR via their NBDs (top) and connections between basket spokes at the DB (bottom).

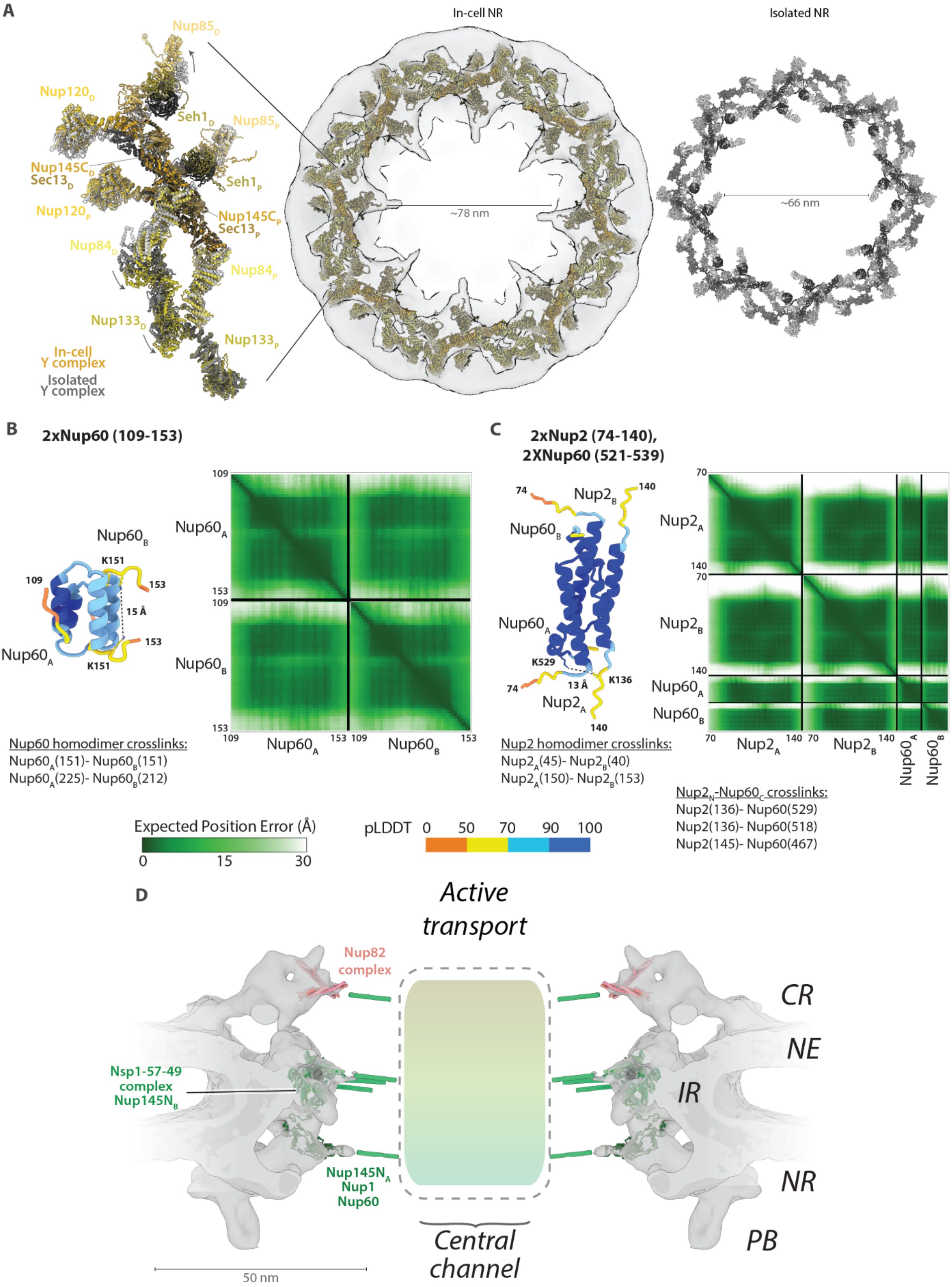


**Figure S3: In-cell structural model with AlphaFold predictions of basket Nups and FG anchor arrangement in the NPC.**

**(A)** Comparison of structural models derived from in-cell cryo-ET (left, this study in the cryo-ET map) and isolated single-particle cryo-EM (right, PDB: 8TIE) double NR and representative single tetradecamer double Y-complex. The NPC undergoes contraction upon removal from the NE resulting in an ~12 nm reduction in diameter from the in-cell (~78 nm) to the isolated (~66 nm) NPC. The conformational changes in the Y-complex to facilitate contraction while maintaining continuity of the NR occur primarily in the distal Y-complex (D subscript) in Nup85, Nup120 and Nup133. **(B)** AF3 prediction of Nup60 dimerization domain (ipTM = 0.60) and relevant proximal crosslinks observed in the overlapping peptide analysis supporting dimerization of Nup60. Crosslink mapped onto the prediction at a distance of 15 Å. **(C)** AF3 prediction of the Nup2 dimerization domain and its interaction with the Nup60 CTD (ipTM = 0.67). Crosslinks consistent with Nup2 homodimerization and Nup2-Nup60 interaction noted and mapped onto the AF3 prediction. **(D)** Updated location of the FG anchors in the in-cell model of the yeast NPC. FG anchors at the CR (Nup82 complex, Nsp1 and Nup159 FGs), IR (Nsp1-Nup57-Nup49 GLFGs and $Nup145N_B$ FGs) and NR (Nup60, Nup1, $Nup145N_A$ FGs) project radially into the central channel.

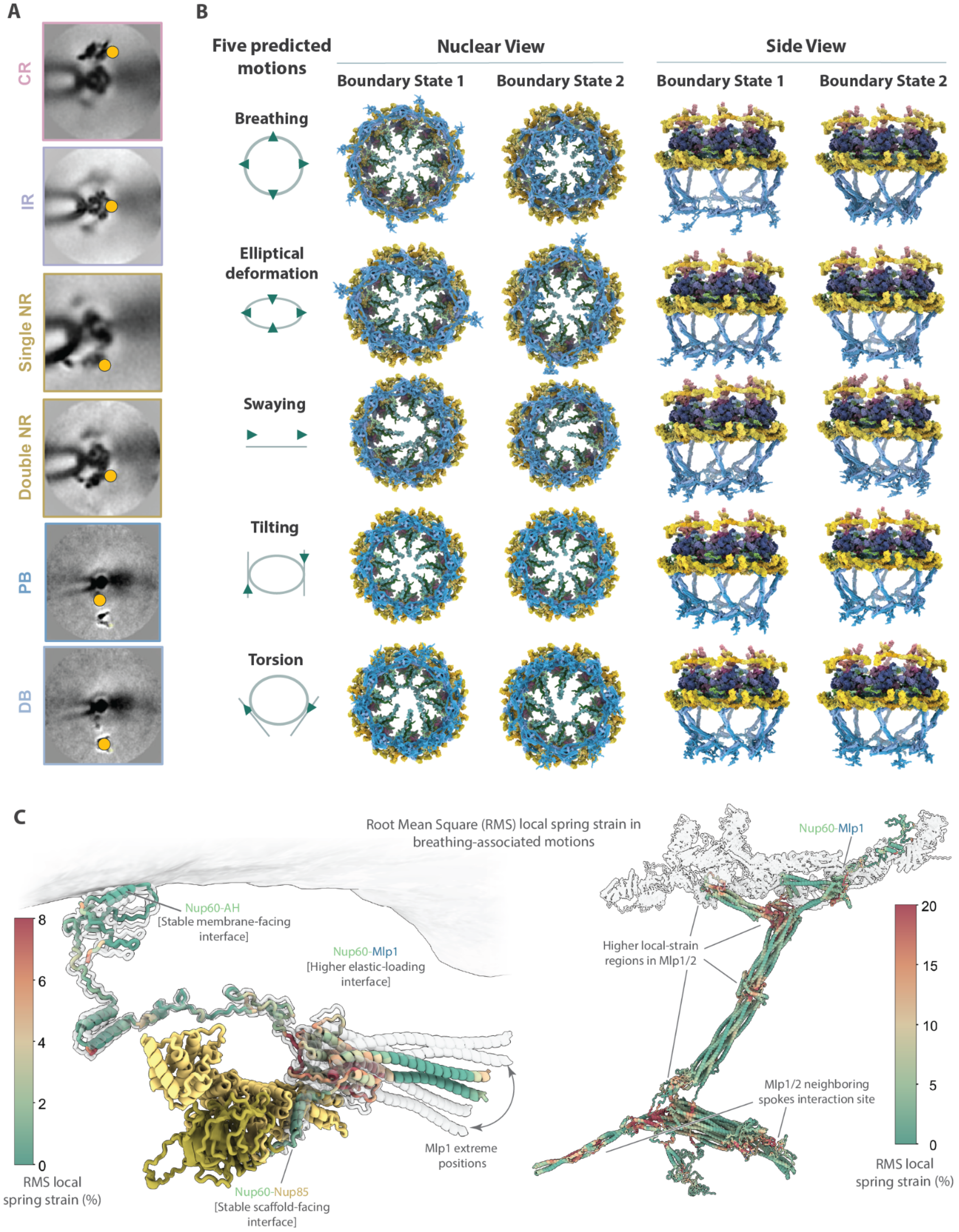


**Figure S4: Cryo-ET-informed modeling of NPC deformation and nuclear basket strain.**
**(A)** Representative subtomograms showing individual ring refinements of the CR (pink, cytoplasmic export platform inclusive), IR (purple), single NR (yellow), double NR (yellow), PB (blue), and DB (light blue) subdomains in the same view as the one spoke cryo-ET density in **Figure 4A**. Each subtomogram is labeled with an orange dot indicating the specific axial positions chosen for cryo-ET deformation heat map analysis. **(B)** Five predicted large-scale NPC motions from the cryo-ET-constrained normal mode model: breathing, elliptical deformation, swaying, tilting, and torsion. The two opposite deformation boundary states are shown from nuclear and side views. **(C)** Local mechanical strain during the breathing motion, shown as root mean square (RMS) spring strain of the modeled elastic network. The Nup60-centered view (left) highlights the relatively stable scaffold-facing contacts and greater strain toward the basket-facing interface, while the Mlp1/2 view (right) reveals localized high-strain regions along the basket and at neighboring spoke interaction sites.

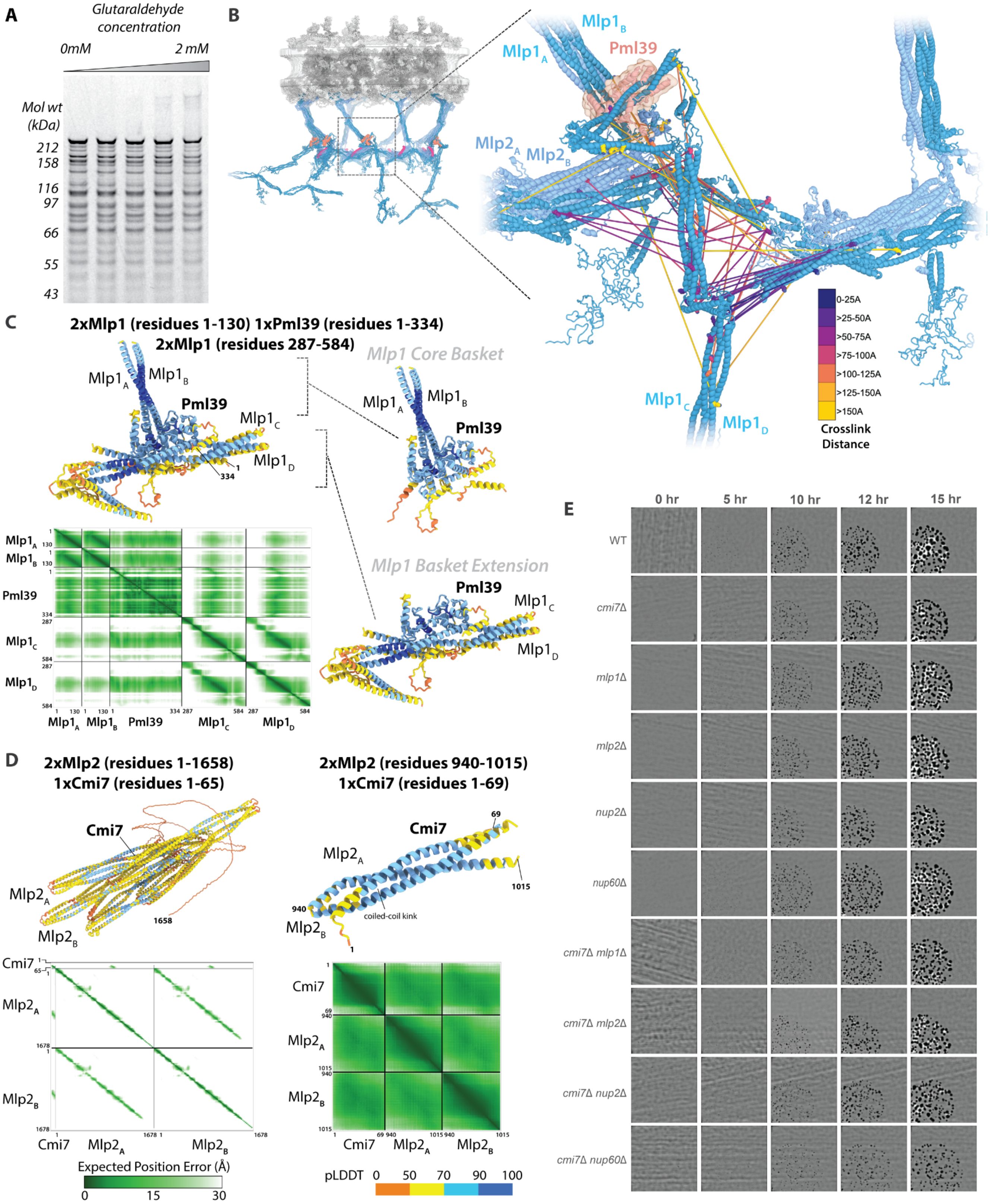


**Figure S5: Characterizing and modeling peripheral interactors and regulators of the nuclear basket.**
**(A)** SDS-PAGE analysis of NPCs affinity purified with increasing concentration of stabilizing glutaraldehyde. Glutaraldehyde stabilizes peripheral components while maintaining the integrity of the core NPC scaffold allowing for identification of labile interactions. **(B)** Distances of crosslinks mapped onto the Pml39-mediated Mlp1 basket extensions in the computed structural model. Crosslinks consistent with Mlp1 extensions colored by shortest distance after rigid body rotations of Mlp1 (residues 1-326, 608-1875) about the NBD-coiled-coil hinge, keeping the Mlp1 NBD (residues 327-607) fixed. **(C)** AF3 prediction (ipTM=0.51) of full-length Pml39 with Mlp1 N-terminus dimer ($Mlp1_{1\text{-}130}$) and NBD region dimer ($Mlp1_{287\text{-}584}$) used for modeling of Mlp1 basket extensions. Pml39-$Mlp1_{1\text{-}130}$ dimer (Mlp1 Core Basket, right, top) and Pml39-$Mlp1_{287\text{-}584}$ dimer (Mlp1 Basket Extension, right, bottom) highlighted for clarity. Predicted Aligned Error (PAE) plot (left, bottom) suggests an interaction between the Pml39 N-terminal helix and Mlp1 NBD residues 400-425 (expected position error < 10 Å) that is consistent with the crosslinking data. **(D)** AF3 prediction of full length Mlp2 dimer with Cmi7 (left, ipTM=0.29). PAE plot suggests interaction between Mlp2 and Cmi7 in the DB region that is consistent with crosslinking evidence. Prediction of the proposed interacting region between Mlp2 dimer and Cmi7 (Mlp2 residues 940-1015, right, ipTM=0.54) is consistent with a trimeric coiled-coil with high confidence (expected position error < 5 Å across three predicted chains). **(E)** Representative colony images from 0, 5, 10, 12, and 15 hours for the basket Nup and Cmi7 deletion strains used in ODELAY analysis.

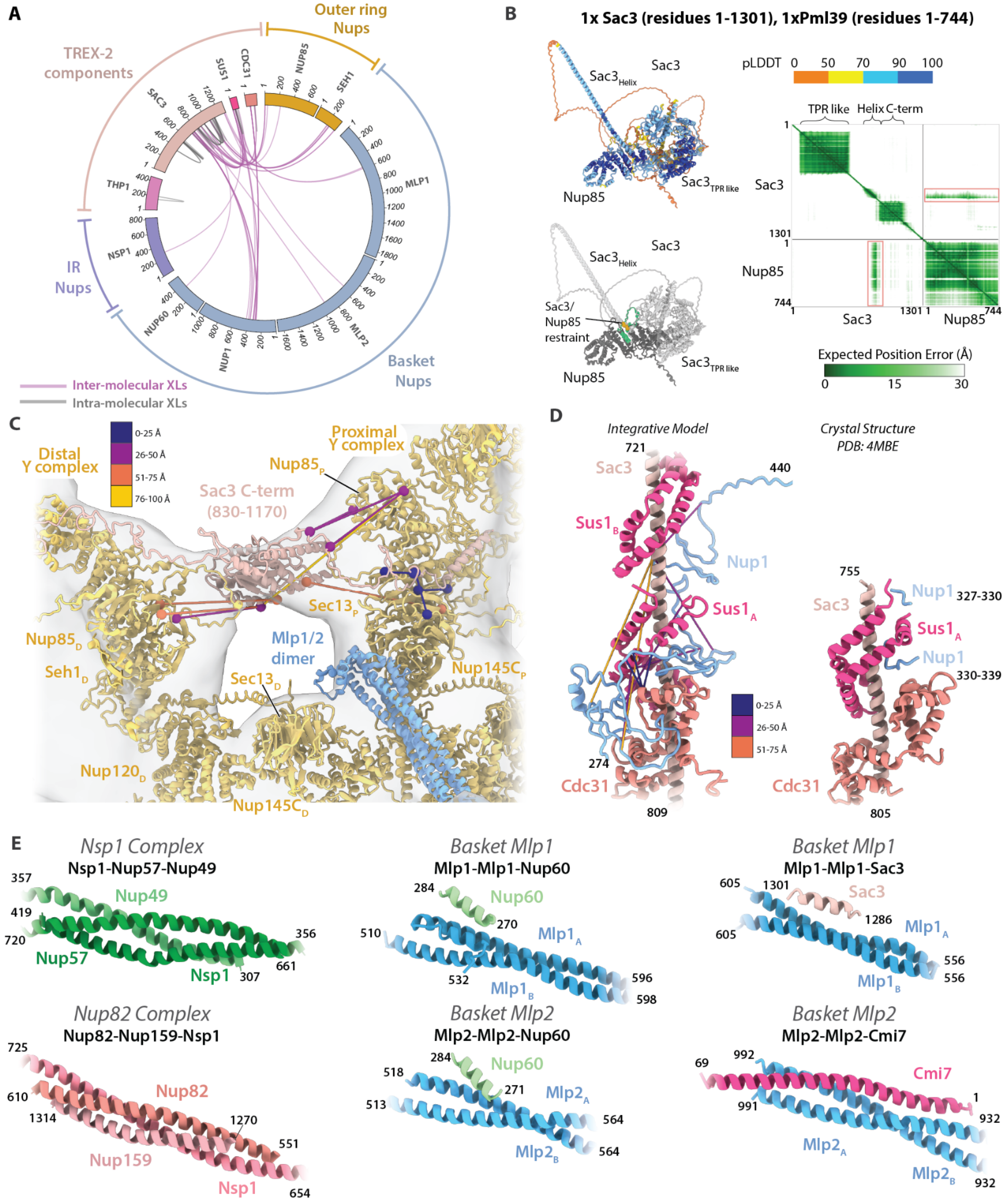



**Figure S6: Modeling the interaction of the TREX-2 complex on the yeast NPC.**

**(A)** Circos plot of crosslinks between TREX-2 components and outer ring, IR, and basket Nups arranged by functional module, with residue positions indicated along each sequence. Inter-molecular crosslinks (magenta), intra-molecular crosslinks (gray). **(B)** AF3 prediction of Sac3 with Nup85 (ipTM=0.57). AF3 predicts an interaction between the Sac3 helix domain and Nup85 (orange box, PAE plot right) that was included as a restraint in integrative modeling. **(C)** Cryo-ET density with fit TREX-2 model showing Sac3 C-terminal region fits the previous unidentified density between Nup85 in the distal and proximal spoke. Crosslinks between TREX-2 and the NR mapped onto the model and colored by approximate length. **(D)** Comparison of the interaction between Nup1 and the TREX-2 complex in the integrative model (left) and crystal structure (right, PDB: 4MBE) of the Sac3-Sus1-Cdc31-Nup1 interaction. Crosslinks from TREX-2 and Nup1 crosslinks mapped onto the corresponding model are consistent with previously observed direct interactions. **(E)** Representative trimeric coiled-coils from the CR (Nup82 complex), IR (Nsp1 complex) and basket with interactors showing the adaptation of the structural motif and extension to the nuclear basket. Nup60 SLiMs and Sac3 CTD form similar trimeric helical bundles via short AHs. Cmi7 interacts with Mlp2 by inserting a hydrophobic face into an exposed hydrophobic patch exposed by a kink in parallel coiled-coils.

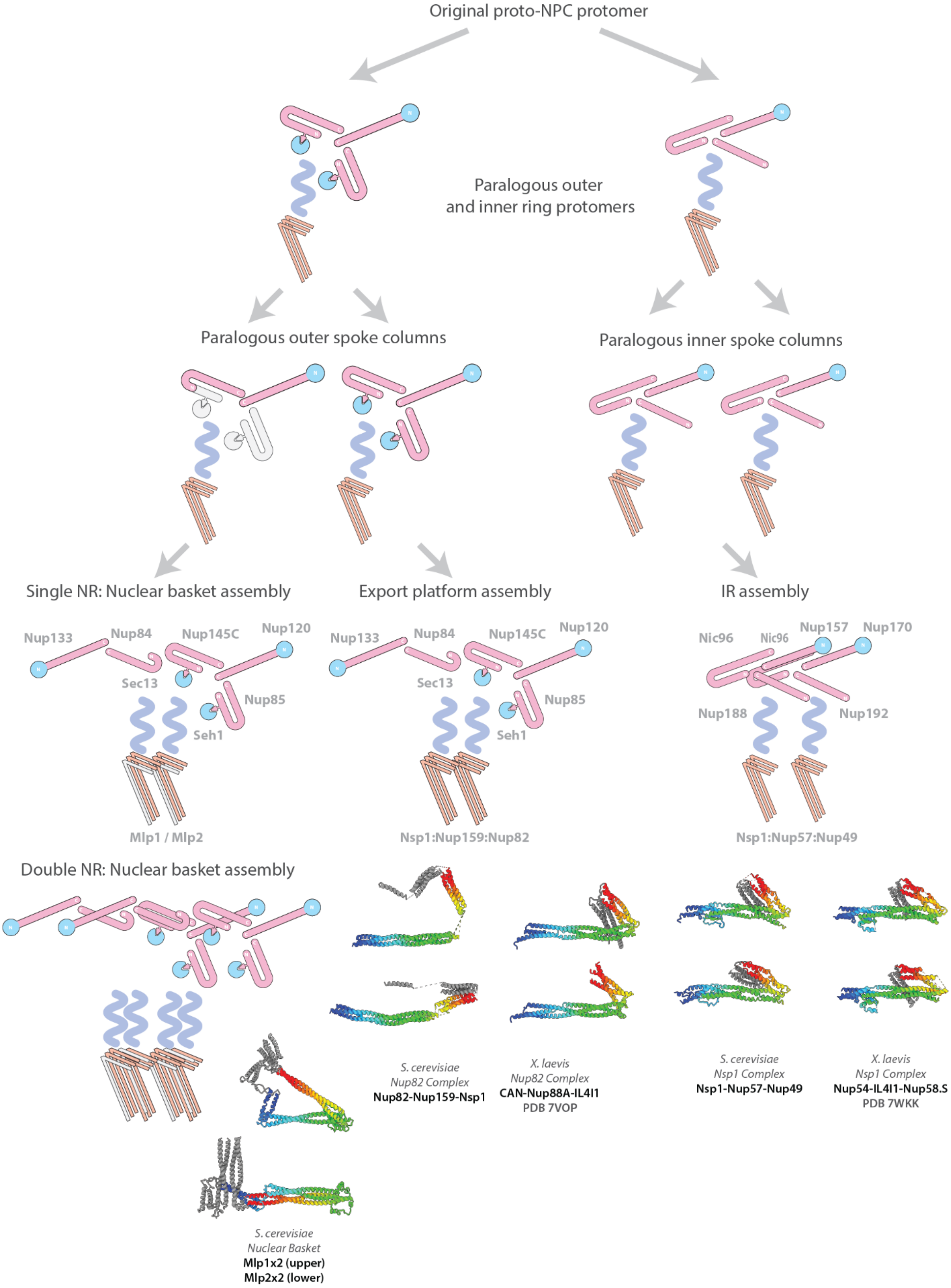


**Figure S7: Evolutionary conservation of the trimeric coiled-coil and extension of the proto-coatamer hypothesis.**
Depiction of the protocoatomer hypothesis of NPC architecture, suggesting that coiled-coil assemblies in the IR, cytoplasmic export platform, and nuclear basket arose from a common ancestral module. COPI- and COPII-like coat elements (pink rounded bars) coupled through flexible connectors (purple wavy lines) to a heterotrimeric coiled-coil bundle (tan and white angular lines). Coiled-coil bundles associated with the IR and outer ring (NR, export platform assembly) precursors gave rise to the nuclear basket (*middle left)*, cytoplasmic export platform (*middle center*), and central channel complex (*middle right*). Further duplications may explain the laterally offset paralogous columns within each NPC spoke and recurring paired coiled-coils. The CR Nsp1-complex Nup82-Nup159-Nsp1 (human Nup88-Nup214-Nup62) and IR Nsp1-complex Nsp1-Nup57-Nup49 (human Nup62-Nup54-Nup58) illustrate conservation of trimeric coiled-coil assemblies both within a species and across species, paralleling the retention of the COPII component Sec13 (blue circle) in the NPC Y-complex. Comparable assemblies occur in the nuclear basket between Mlp1/2 (human TPR) dimeric coiled-coil scaffolds (rainbow helical models, *bottom*) and helices of core and peripheral basket components Nup60 (human Nup153), Sac3 (human GANP), Pml39 (human ZC3HC1), Cmi7 (**Figure S6**).

**Movie S1: Flexibility of the NPC based on a cryo-ET map.**

#### Table S1: Information and spatial restraints for integrative modeling of the yeast NPC/basket and TREX-2.

| Model | Experimental/computational information | Spatial information provided | Use in modeling | Reference |
|---|---|---|---|---|
| NPC | Quantitative MS and biochemical quantification | Stoichiometry of Nups and basket components (**Table S2**). | Model construction | [35] |
| NPC | XL-MS | Combined experimental database: 3,663 unique NPC crosslinks. Modeling subset: 2,227 unique intra- and inter-molecular crosslinks. A total of 1,967 crosslinks were modeled. This includes mapping of Nup100/Nup116 crosslinks onto Nup145N. | Model construction | [14,17,35] |
| NPC | In-cell cryo-ET | Overall NPC and basket shape; refined double NR with 5,990 particles (individual spoke positions) from 981 unique NPCs; basket struts/distal region; basket-anchor and NR-IR connector densities; positions of fitted scaffold rings. | Model construction and validation | This study, [2] |
| NPC | Prior NPC structural models | NR and IR starting models: PDB 8TIE and 8TJ5. CR starting models: PDB 7N9F. Models refitted into the common C8 cryo-ET reference frame. | Model construction | [31,32] |
| NPC | AF2 and AF3 predictions | Starting models for Mlp1/2, Nup1, Nup2, Nup60, Nup145N, Cmi7, Pml39; Nup60 and Nup2 dimer interfaces; Nup145N alternative binary binding modes. | Model construction | [38,39,125] |
| NPC | Coiled-coil and secondary-structure prediction | Mlp1/2 coiled-coil propensities and heptad registers; Nup1 and Nup60 helices; sequence connectivity. | Model construction | [126,127] |
| NPC | COCONUT and MODELLER | Construction/refinement of Mlp1/2 coiled-coils and helical regions of Nup1/Nup60; stereochemical optimization. | Model construction | [37,128,129] |
| NPC | Biochemical interaction data | Interactions involving Mlp1/2, Nup60, Nup2, Nup85, Nup145N, Nup170, Nup188 and Nup192; used as proximity/domain-distance restraints where spatially defined. | Model construction | [16,41] |
| NPC | Nup145N structural information | Six alternative Nup145N dimerization binding modes: yeast PDB 3KES; Chaetomium PDB 5HB5 and 5HB6; three AF2 Chaetomium models. These modes were used to parameterize the BBM restraint. | Model construction | This study;<br>[49,130]<br>BBM restraint (**Table S2**) |
| NPC | Cryo-ET-derived NE geometry | Half-torus membrane representation fit with BagelFit; used to restrain Nup1 and Nup60 AHs. Best-fit Bayesian3D cross-correlation coefficient: 0.9936. | Model construction | This study |
| NPC | Cryo-ET GMM representation | Mask-guided GMM decomposition; fewer Gaussians in scaffold-occupied regions and more in orphan/basket-anchor densities. Final number of Gaussian components: 500. | Model construction | This study |
| NPC | Cmi7 XL-MS | Six crosslinks used to position Cmi7 on the Mlp2 scaffold and evaluate the coiled-coil interface. | Model construction /local interface analysis | This study |
| NPC | Pml39 XL-MS | Three crosslinks used to position Pml39 within the basket. | Model construction / local interface analysis | This study |
| TREX-2 | TREX-2 composition | Modeled subunits: Sac3, Cdc31, Sus1, Thp1, Sem1. | Model construction | [67,131] |
| TREX-2 | Experimental and/or predicted TREX-2 models | Starting models for TREX-2 subunits and the Sac3 NPC-binding helical region; biochemical interactions. | Model construction | [14,68,132] |
| TREX-2 | TREX-2 XL-MS | Total 74 crosslinks in the dataset; Out of these 71 were mapped onto the structured regions and scored. 38 intra-complex crosslinks and 33 crosslinks connecting TREX-2 to NPC/basket components, including Sac3-associated restraints. | Model construction | This study |
| TREX-2 | Refined NPC/basket model | Provides the fixed or locally flexible structural context for TREX-2 placement at the nuclear face of the NPC. | Model construction | This study |

### Table S2: Summary of integrative modeling of the yeast NPC with nuclear basket.

| Stage | Parameter | Definition |
| --- | --- | --- |
| **1** | **Gathering data** | |
| 1 | Prior models | NR and IR: PDB 8TIE and 8TJ5; CR: PDB 7N9F. All scaffold models were refitted as rigid bodies under C8 symmetry.<br>[31,32] |
| 1 | Starting models of flexible/peripheral components | Mlp1, Mlp2, Nup1, Nup2, Nup60, Nup145N, Cmi7, and Pml39 from AF2/AF3, COCONUT, experimental structural models and sequence-based predictions (**Table S1**). |
| 1 | Sequences / UniProt IDs | Mlp1:Q02455; Mlp2:P40457; Nup1:P20676; Nup2:P32499; Nup60:P39705; Nup145N:P49687; Cmi7:Q3E7Z5; Pml39:Q03760. |
| 1 | Physical principles and statistical preferences | Excluded volume; sequence connectivity; polymer-based distance bounds for disordered segments. |
| 1 | Experimental information | **Table S1**. |
| **2** | **Representing the system** | |
| 2 | Explicitly modeled symmetry units | Two adjacent spokes, generated from the explicitly sampled local model using eightfold NPC symmetry. |
| 2 | CR and cytoplasmic export platform (EP) representation | Per spoke, the CR and EP are composed of Nup120:1, Nup85:1, Nup145C:1, Sec13:1, Seh1:1, Nup84:1, Nup133:1, Nup82:2, Nup159:2, Nsp1:2 and Dyn2:6; 19 protein copies. |
| 2 | IR representation | Per spoke, the IR is composed of Nup170:2, Nup157:2, Nsp1:4, Nup57:4, Nup49:4, Nup192:2, Nup188:2, Nic96:4, Nup53:2 and Nup59:2; 28 protein copies. |
| 2 | NR representation | Per spoke, the NR is composed of Nup120:2, Nup85:2, Nup145C:2, Sec13:2, Seh1:2, Nup84:2 and Nup133:2; 14 protein copies. |
| 2 | Basketrepresentation | Per spoke, the basket is composed of Mlp1:2, Mlp2:2, Nup1:1, Nup2:2, Nup60:2, Nup145N:2, Cmi7:1 and Pml39:1; 13 protein copies. |
| 2 | Total explicitly modeled system in two spokes | 148 protein chains of 28 protein types, comprising the CR, EP, IR, NR, and basket, excluding TREX-2. |
| 2 | Mlp1 representation | Separate homodimer. Coiled-coil segments defined from PCOILS (probability cutoff 0.5), AF2 models evaluated at pLDDT 60/65/70, heptad analysis and COCONUT; MODELLER used for stereochemical refinement. Mlp1 structured segments: 71-182, 191-231, 234-328, 337-367, 387-416, 420-490, 533-605, 625-723, 745-881, 935-1023, 1053-1126, 1141-1198, 1213-1287, 1306-1380, 1394-1459, 1464-1499, 1515-1530, 1533-1557, 1576-1606, 1642-1685.<br>[37,38,128,129] |
| 2 | Mlp1 flexible regions | Mlp1 flexible regions: 1-70, 183-190, 232-233, 329-336, 368-386, 417-419, 491-532, 606-624, 724-744, 882-934, 1024-1052, 1127-1140, 1199-1212, 1288-1305, 1381-1393, 1460-1463, 1500-1514, 1531-1532, 1558-1575, 1607-1641, 1686-1875. |
| 2 | Mlp2 representation | Separate homodimer. Coiled-coil segments defined from PCOILS (probability cutoff 0.5), AF2 models evaluated at pLDDT 60/65/70, heptad analysis and COCONUT; MODELLER used for stereochemical refinement. Mlp2 structured segments: 50-176, 210-296, 317-338, 359-399, 410-471, 513-602, 612-690, 699-729, 735-862, 879-901, 907-995, 1015-1079, 1098-1152, 1164-1223, 1255-1340, 1392-1410, 1441-1457. |
| | Mlp2 flexible regions | Mlp2 flexible regions: 1-25, 26-49, 177-209, 297-316, 339-358, 400-409, 472-512, 603-611, 691-698, 730-734, 863-878, 902-906, 996-1014, 1080-1097, 1153-1163, 1224-1254, 1341-1391, 1411-1440, 1458-1679. |
| 2 | Nup60 representation | Helical regions identified from secondary-structure prediction and AF3 predicted dimerization interface residues 113-154 at pLDDT cutoff 55. N-terminal AH residues 27-47 membrane-restrained. [41]. |
| 2 | Nup1 representation | Predominantly disordered; N-terminal AH residues 16-27 plus six additional AHs identified from sequence-based secondary-structure prediction and modeled with COCONUT. [41]. |
| 2 | Nup2 representation | AF3-derived dimeric core retained; Nup2 structured regions include residues 83-136 and 602-720. Disordered connectors restrained by a polymer-scaling upper bound. [133]. |
| 2 | Nup145N representation | Two copies per spoke. Monomer structural models from AF3. Six alternative dimerization modes encoded using a BBM restraint: PDB 3KES, 5HB5, 5HB6 and three AF2 Chaetomium models. Additional 5-15 Å interface restraints mapped from homologous models including PDB 7TBI. |
| 2 | Cmi7 representation | AF3 starting model; six crosslinks to the Mlp scaffold. Local Mlp2-Cmi7 interface. |
| 2 | Pml39 representation | AF3 starting model; three crosslinks to the basket. |
| 2 | NE representation | Half-torus fitted to segmented cryo-ET membrane with BagelFit. Best-fit Bayesian3D cross-correlation = 0.9936. Major radius = 650 Å; minor radius = 125 Å; thickness = 40 Å. |
| 2 | XL-MS restraints | Upper-bound restraints between crosslinked residues; distance thresholds: Crosslinkers: DSS = 26 Å, BS3 = 26 Å, EDC = 16 Å |
| 2 | Other spatial restraints | Membrane-positioning restraints; Mlp positional/upper-bound restraints; biochemical/proximity restraints; Nup2 polymer upper bound; sequence connectivity; excluded volume. |
| **3** | **Structural sampling** | |
| 3 | Sampling method | Replica Exchange Gibbs sampling based on Metropolis Monte Carlo<br>[134,135] |
| 3 | Replica-exchange temperature range | 1.0-4.0 |
| 3 | Number of replicas | 4 |
| 3 | Number of independent runs | 200 per part |
| 3 | Flexible-bead mover | Random translation up to 5 Å |
| 3 | Rigid-body mover | Translation = 5 Å; rotation = 5 degrees. |

| Stage | Parameter | Definition | | | |
|---|---|---|---|---|---|
| 3 | Staged basket sampling | Part 1: proximal Mlp1 and basket anchors Nup1, Nup2, Nup60, and Nup145N;<br>Part 2: distal Mlp1, Cmi7, and Pml39;<br>Part 3: proximal Mlp1 and Mlp2 with Nup60;<br>Part 4: distal Mlp1 and Mlp2 with Cmi7 and Pml39 | | | |
| **4** | **Analysis and validation** | Part 1 | Part 2 | Part 3 | Part 4 |
| 4 | Equilibrated models selected for validation | 27,249 | 3,449 | 24,441 | 20,808 |
| 4 | Independent samples A/B | 14,311 / 12,938 | 1,750 / 1,699 | 11,822 / 12,619 | 10,618 / 10,190 |
| 4 | RMSD-clustering subsamples A/B | 1,999 / 2,000 | 1,000 / 1,000 | 500 / 500 | 100 / 100 |
| 4 | Kolmogorov-Smirnov p-value / D | $5.79 \times 10^{-5}$ / 0.072 | 0 / 0.999 | $1.00 \times 10^{-5}$ / 0.156 | 0.368 / 0.130 |
| 4 | Sampling precision (Å) | 16.22 | 48.16 | 16.6 | 20.49 |
| 4 | Homogeneity of proportions $\chi^2$-test / Cramér’s V | 1.000 / 0.000 | 1.000 / 0.000 | 0.163 / 0.044 | 1.000 / 0.000 |
| 4 | Number of clusters | 1 | 1 | 2 | 1 |
| 4 | Cluster populations | 1,999 / 2,000 (100%) | 1,000 / 997 (99.85%) | 442 / 456 (89.8%) and 55 / 41 (9.6%) | 75 / 92 (83.5%) |
| 4 | Cluster precisions (Å) | 12.14 | 32.41 | 13.71 and 11.89 | 14.91 |
| 4 | Regional model precision (Positional RMS spread) (Å) | PB<br>(Mlp1:aa1-881;<br>Mlp2:aa1-862) | DB<br>(Mlp1:aa882-1875;<br>Mlp2:aa863-1679) | Basket anchors<br>(Nup1:aa200-350;<br>Nup60:aa250-320<br>Nup145N:aa250-605) | |
| | | 19.0 | 71.5 | 29.8 | |
| 4 | Input XL-MS restraint satisfaction | 1,614 / 1,967 unique evaluated pairs (82.1%) at distance cutoff of 35 Å | | | |
| 4 | Cryo-ET restraint satisfaction | At a cryo-ET contour level of $3.12 \times 10^{-9}$, 99.69% of the upper-basket localization density and 95.70% of the lower-basket localization density fell inside the contour. Overall satisfaction was 98.65% across 7,199 models. | | | |
| 4 | Excluded volume restraint satisfaction | Satisfaction was 99.30% within the NPC, 99.75% within TREX-2, and 99.91% at the NPC-TREX-2 interface. A bead pair was counted as a violation if its spheres overlapped by more than 1 Å. Scored over 7,399 models including 200 models of TREX-2. | | | |
| **5** | **Software and data availability** | | | | |
| 5 | Integrative modeling | IMP version 2.24 [136]. | | | |
| 5 | Structural model prediction / comparative modeling | AF2/AF3; COCONUT; MODELLER;<br>[37,38,128,129] | | | |
| 5 | BBM repo and examples | https://integrativemodeling.org/; https://github.com/salilab/BBM-examples | | | |
| 5 | Cryo-ET GMM | GMMBuilder: https://github.com/neeleshsoni21/GMMBuilder | | | |
| 5 | COCONUT | https://github.com/neeleshsoni21/COCONUT [37] | | | |
| 5 | Membrane fitting | BagelFit: https://github.com/neeleshsoni21/BagelFit | | | |
| 5 | Visualization | UCSF ChimeraX; [137] | | | |
| 5 | Modeling and analysis scripts | The repository link will be provided upon publication. | | | |
| 5 | Model deposition | PDB-IHM accession IDs will be provided upon publication. | | | |

### Table S3: Summary of the integrative modeling of TREX-2 at the NPC.

| Stage | Parameter | Value / definition |
| --- | --- | --- |
| **1** | **Gathering data** | |
| 1 | Prior models | Refined three-spoke yeast NPC and nuclear basket Model B (**Table S2**), with a prepositioned TREX-2 model. |
| 1 | TREX-2 composition | Sac3:1; Cdc31:1; Sus1:2; Thp1:1; Sem1:1 |
| 1 | Sequences / UniProt IDs | Sac3:P46674; Cdc31:P06704; Sus1:Q6WNK7; Thp1:Q08231; Sem1:O94742 |
| 1 | Prior experimental structural models and AF3 models | PDB: 3FWC, 4MBE, 5UBP; Sac3-Nup8 AF3 models |
| 1 | Additional biochemical/localization information | Sac3-Nup1 interaction [68] |
| **2** | **Representing the system** | |
| 2 | NPC scaffold used for TREX-2 modeling | Three spoke model built from the C8-symmetrized two spoke model described in **Table S2**. |
| 2 | NPC proteins degrees of freedom during TREX-2 sampling | Scaffold and basket components were held fixed except for portions of Nup1 280-440 and Nup60 312-397. TREX-2 was placed on the reference spoke. |
| 2 | TREX-2 structured components | Sac3 131-549, 571-587, 695-829, 891-1095, 1101-1132, and 1282-1301. Cdc31 15-159. Sus1 copy 1, 7-93. Sus1 copy 2, 6-91. Thp1 1-455. Sem1 1-89. Structured regions were represented at 1 and 10 residues per bead. |
| 2 | TREX-2 flexible/unresolved components | 50 residues per bead: Sac3 1-130 and 588-694. 5 residues per bead: Sac3 830-890. 10 residues per bead: Sac3 550-570, 1096-1100, and 1133-1281, Cdc31 1-14 and 160-161, Sus1 copy 1 residues 1-6 and 94-96, and Sus1 copy 2 residues 1-5 and 92-96. |
| 2 | Sac3 NPC-binding helix | Sac3 695-829 formed one intermolecular rigid body with Cdc31 15-159 and both structured Sus1 copies. Sac3 residues 767, 775, 779, 819, and 827 were used in the Nup1 and Nup85 distance restraints. Sac3 891-1095 formed a separate rigid body carrying the modeled density. |
| 2 | Spatial restraints | Intra-TREX-2 and TREX-2-NPC/basket XL-MS restraints, additional Nup1/Nup60-linked XL-MS, sequence connectivity, excluded volume at one-residue resolution for selected groups, five Sac3-Nup1/Nup85 distance restraints, and Nup1 FG restraints. |
| 2 | XL-MS distance threshold | 26 Å. |
| 2 | Cryo-ET/GMM restraint | The Bayesian Gaussian EM restraint to density of Sac3 891-1095 on the reference spoke. |
| **3** | **Structural sampling** | |
| 3 | Sampling method | Replica Exchange Gibbs sampling based on Metropolis Monte Carlo [134,135] |
| 3 | Starting configuration | TREX-2 randomized/initialized within 200 Å of the NPC-associated restraints. |
| 3 | Replica-exchange temperature range | 1-4.0 |
| 3 | Number of independent runs | 5 |
| 3 | Number of models generated | 246,148 |
| 3 | Rigid-body mover | Translation = 1 Å; rotation = 5 degrees. |
| 3 | Flexible-bead translation | 2 Å. |
| 3 | Total sampling time / compute | 33.54 hours of wall time |
| **4** | **Analysis and validation** | |
| 4 | Equilibrated good-scoring models | 38,678 in selected HDBSCAN score cluster 0 |
| 4 | Independent samples A/B | 23,431 / 15,247 selected models |
| 4 | RMSD-clustering subsamples A/B | 100 / 100 |
| 4 | Kolmogorov-Smirnov p-value / D | $1.75 \times 10^{-6}$ / 0.370 |
| 4 | Sampling precision | 61.42 Å. |
| 4 | Homogeneity of proportions $\chi^2$-test / Cramér’s V | 1.0 / 0.0. |
| 4 | Number of clusters | 1 |
| 4 | Cluster populations | 71/95 or 166/200 (83%) |
| 4 | Cluster precision | 39.3 Å. |
| 4 | Intra-TREX-2 XL-MS satisfaction | 37 out of 38 evaluable; satisfied 32 of 37(86.5%) |
| 4 | TREX-2-to-NPC/basket XL-MS satisfaction | 30 out of 33 evaluable; satisfied 18 of 30(60.0%) |
| **5** | **Software and data availability** | |
| 5 | Integrative modeling | IMP version 2.24 [136]. |
| 5 | Modeling and analysis scripts | The repository link and PDB-IHM accession IDs will be provided upon publication. |

### Table S4: Modeling deformation of the NPC based on a Cryo-ET map.

| Modeling feature | Definition and parameters | Rationale or interpretation |
| --- | --- | --- |
| **System and representation** | Refined C8 yeast NPC including the CR, IR, NR, PB and DB, excluding TREX-2. One Cα site per represented residue (363,032 sites); structured domains and coiled-coils are rigid RTB blocks, and flexible regions are grouped into blocks of 3, 10 or 50 residues (19,096 blocks total). | Identifies the reference model and distinguishes residue-level representation from RTB-level flexibility. |
| **Cryo-ET input** | Matched coordinates from eight-spoke subtomogram refinements [2]. Four layer comparisons: CR–IR, NR-IR, PB-NR and DB-NR. Each NPC was registered to its reference ring and expressed in the local cylindrical frame. | Uses structural differences among NPCs as experimental inputs, rather than time-resolved motions. |
| **Deformation descriptors** | Let $\Delta r_s$, $\Delta t_s$ and $\Delta z_s$ denote radial, tangential and axial spoke offsets. Breathing $B = (1/8)\Sigma_s \Delta r_s$; sway $S = \lVert \Delta x_{centroid,xy} \rVert$. Define $F_k(x) = (2/8)\lvert \Sigma_s x_s \exp(-ik\theta_s) \rvert$. Tilt = $F_1(\Delta z)$, ellipse = $F_2(\Delta r)$, torsion = $F_1(\Delta t)$. | Separates five patterns of collective structural deformation using their azimuthal harmonics. |
| **Cryo-ET-calibrated amplitudes** | One population SD of each descriptor, in Å. Values in CR-IR, NR-IR, PB-NR, DB-NR order:<br>Breathing: 23.86, 12.02, 51.70, 107.19<br>Sway: 19.10, 10.07, 37.22, 75.56<br>Tilt: 10.76, 8.92, 25.96, 59.70<br>Ellipse: 20.15, 12.55, 46.38, 98.06<br>Torsion: 23.43, 12.48, 50.80, 103.97 | Sets the representative amplitude of each imposed structural difference from the measured ensemble variability. |
| **Overall scoring function** | $E(q) = ½q^T(H_{eff} + \lambda I)q = E_{ANM} + E_{bb} + E_{C0} + E_{bend} + E_{ori} + E_{int} + E_{ring} + E_{mem} + E_{reg}$. Here $q$ is the reduced rotation–translation of blocks (RTB) displacement vector, $I$ is the identity matrix and $H_{eff}$ comprises the Hessians of the eight structural terms below; $E_{reg} = ½\lambda \lVert q \rVert^2$. | Defines the single objective minimized for all five deformation classes. |
| **Elastic network energy** | $E_{ANM} = ½\Sigma\, \gamma_{ij}\delta_{ij}^2$ over unordered Cα contacts within 15 Å. Base stiffness $\gamma_0 = 1$ in relative units (RTB anisotropic network; [117,118,138,139]). For $u = Pq$, $P$ is the RTB projection and $\delta_{ij} = \hat{n}_{ij} \cdot (u_j - u_i)$ is the linear distance change along the unit reference separation $\hat{n}_{ij}$. | Preserves local structural connectivity while allowing collective deformation. |
| **Cryo-ET weighting** | $\gamma_{ij} = \gamma_0 \surd(k_i k_j) s_{gh}$, where $k_i = \text{clip}[1.68338/(V_g + 10^{-6}), 0.30, 3.00]$. $V_g$ is the IR-normalized mean total positional variance (radial + tangential + axial); CR, IR, NR, PB, DB values were 11.67858, 1, 1.68338, 45.05349, 172.38898. For layer pair $g,h$, $a_{gh} = 1/\surd(V_g V_h)$; $s_{gh} = \text{clip}[(a_{gh}/\text{median}(a))^{0.5}, 0, 5]$ over 15 unique layer pairs. | Regions with greater measured variability were modeled as softer. Clipping limits extreme scaling. This modifies contact stiffness, rather than adding a separate energy. |
| **Backbone distance restraints** | $E_{bb} = ½\Sigma\, \Delta\gamma_{ij}\delta_{ij}^2$; $\Delta\gamma_{ij} = \max(0, K - \gamma_{ij})$. $K = 100\gamma_0$ for consecutive same-chain Cα pairs (≤4.5 Å) and $20\gamma_0$ for next-nearest pairs (≤8.5 Å; intermediate residue present), across RTB boundaries. | Strong 1-2 springs preserve covalent connectivity; fivefold weaker 1-3 springs discourage sharp bends while retaining flexibility. |
| **Shared-point continuity** | $E_{C0} = ½\Sigma\, k_{C0} \lVert u_a(p) - u_b(p) \rVert^2$. At consecutive cross-block Cα pairs ≤4.5 Å, $p$ is the midpoint; $u_a(p) = t_a + \omega_a \times (p - c_a)$, with block translation $t$, rotation $\omega$ and center $c$. $k_{C0} = 100\gamma_0$; $500\gamma_0$ for chain-ID prefixes h, i, j, k, v and w. | Prevents separation of covalently connected blocks, including transverse gaps, without prohibiting rotation about the shared point. |
| **Local bending** | $E_{bend} = ½\Sigma\, k_b \lVert \omega_a - \omega_b \rVert^2$; $k_b = m\gamma_0 L^2$, $L = 10$ Å. For adjacent covalently connected blocks, $m = 0.25$ along Mlp1/2, an additional 1 over distal Mlp1 1686-1875 and Mlp2 1458-1679, and 5 in Nup2 1-82 and 137-601. | Suppresses excessive inter-block hinging, with additional restraints on distal or highly segmented regions. |
| **Orientation restraints** | $E_{ori} = ½\Sigma\, k_o \lVert \omega_{target} - \omega_{anchor} \rVert^2$; $k_o = 0.25\gamma_0 L^2$, $L = 10$ Å. Distal Mlp1 1686-1875 and Mlp2 1458-1679 blocks are restrained relative to blocks containing residues 1685 and 1457, respectively. | Discourages unrealistic rotation of distal regions relative to their proximal structured anchor. |
| **Persistent interfaces** | $E_{int} = ½\Sigma\, 4\gamma_{ij}\delta_{ij}^2$; added to ordinary Anisotropic Network Model (ANM) contacts for total $5\gamma_{ij}$. Up to 30 closest pairs within 15 Å per specified chain pair. Interfaces: Nup60 254-284/Mlp1 520-560; Nup60 285-330/Nup85 100-430; Nup60 505-539/Nup2 83-136; Nup1 242-340/Nup145N 280-400. | Known interfaces are maintained more strongly than ordinary noncovalent contacts, while retaining compliance. |
| **Ring and CR–IR connectivity** | $E_{ring} = ½\Sigma\, \gamma_{ij}\delta_{ij}^2$ for prescribed additional pairs outside the ordinary 15 Å cutoff. Selection cutoffs: 20 Å for CR closure, 30 Å for IR closure, and 45 Å for CR-IR coupling; repeated over eight spokes. | Maintains ring connectivity and coupling between layers without introducing excessive stiffness. |
| **Membrane association** | $E_{mem} = ½\Sigma_i[0.30\gamma_0(u_i \cdot e_{r,i})^2 + 0.05\gamma_0(u_i \cdot e_z)^2]$. The selected membrane-facing sites include Nup120, Nup133, Nup1, Nup60, Nup157 and Nup170. $e_{r,i}$ and $e_z$ are local radial and pore-axis unit directions; tangential stiffness is zero. | Weak per-site radial anchoring with softer axial restraint and unrestrained circumferential sliding. |
| **Displacement constraints** | $Cq = d$ imposes the four cryo-ET-calibrated eight-spoke displacement patterns. Six additional basket cross-sections interpolate targets at 25, 50 and 75% of each of the NR-PB and PB-DB intervals along Mlp1/2 (240 physical constraint rows). | Distributes the imposed layer differences along the basket without imposing time-dependent kinetics. |
| **Minimum-energy solve** | $q^* = \arg\min_q ½q^T(H_{eff} + \lambda I)q$, subject to $Cq = d$ and $G^T q = 0$. $G$ encodes the six global rigid-body directions; $\lambda = 1.87 \times 10^{-8}$ ($E_{reg} = ½\lambda \lVert q \rVert^2$). | Selects the lowest-energy deformation consistent with the imposed offsets, excludes overall rigid-body displacement, and stabilizes the numerical solve. |
| **Interpolated configurations** | Linearized RTB configurations $q(a) = aq^*$, over nominal amplitude $a \in [-1, +1]$; 31 frames for the full NPC and 61 for the basket/NR view. | Illustrates modeled structural differences. The frames are not a time-resolved trajectory or measurements of motion rates. |
| **Internal consistency and ET comparison** | Recomputed target amplitudes and all five descriptors to check target recovery and cross-talk. Compared modeled displacements with the cryo-ET ensemble in descriptor and spoke space; assessed structural-restraint satisfaction as internal consistency. | These are checks of calibration and restraint satisfaction, not independent validation of data or restraints used to construct the model. |

#### Table S5: ODELAY statistical analysis.

| Strain | LRT test P-value | FDR-adjusted P-value (Bonferroni) |
| --- | --- | --- |
| *cmi7Δ*, *nup60Δ* | 9.1118E-12 | 8.20062E-11 |
| *cmi7Δ*, *nup2Δ* | 0.002338613 | 0.02104752 |
| *cmi7Δ*, *mlp1Δ* | 0.010450523 | 0.094054703 |
| *nup2Δ* | 0.011702387 | 0.105321485 |
| *nup60Δ* | 0.013692703 | 0.123234326 |
| *cmi7Δ* | 0.016686795 | 0.150181152 |
| *mlp2Δ* | 0.018090757 | 0.162816812 |
| *cmi7Δ*, *mlp2Δ* | 0.027875153 | 0.250876377 |
| *mlp1Δ* | 0.030243194 | 0.272188742 |

#### Table S6: Strains used.

| Strain | Genotype | Reference |
| --- | --- | --- |
| Gle1-PPX-PrA | MATα ade2-1 ura3-1 his3-11,15 trp1-1 leu2-3,112 can1-100 *Gle1*-PPX-ProteinA::*SpHIS5* | [2] |
| Dbp5-PPX-GFP | MATa his3Δ200 trp1Δ63 leu2Δ0 met15Δ0 ura3Δ0 *Dbp5*-PPX-GFP::*TRP1* | [2] |
| Crm1-GFP | *DBY2316 (MATa ade2-1 can1-100 his3-11,15 leu2-3,112 trp1-1 ura3-1 CRM1-x-GFP::kanMX6)* | [36] |
| BY4741 | *MATa his3Δ1 leu2Δ0 met15Δ0 ura3Δ0* | [140] |
| *cmi7*Δ | *MATa his3Δ1 leu2Δ0 met15Δ0 ura3Δ0 cmi7Δ::NatMx* | This Study |
| *mlp1*Δ | *MATa his3Δ1 leu2Δ0 met15Δ0 ura3Δ0 mlp1Δ::kanMx* | This Study |
| *mlp2*Δ | *MATa his3Δ1 leu2Δ0 met15Δ0 ura3Δ0 mlp2Δ::kanMx* | This Study |
| *nup2*Δ | *MATa his3Δ1 leu2Δ0 met15Δ0 ura3Δ0 nup2Δ::kanMx* | This Study |
| *nup60*Δ | *MATa his3Δ1 leu2Δ0 met15Δ0 ura3Δ0 nup60Δ::kanMx* | This Study |
| *cmi7*Δ *mlp1*Δ | *MATa his3Δ1 leu2Δ0 met15Δ0 ura3Δ0 cmi7Δ::NatMx mlp1Δ::kanMx* | This Study |
| *cmi7*Δ *mlp2*Δ | *MATa his3Δ1 leu2Δ0 met15Δ0 ura3Δ0 cmi7Δ::NatMx mlp2Δ::KanMx* | This Study |
| *cmi7*Δ *nup2*Δ | *MATa his3Δ1 leu2Δ0 met15Δ0 ura3Δ0 cmi7Δ::NatMx nup2Δ::KanMx* | This Study |
| *cmi7*Δ *nup60*Δ | *MATa his3Δ1 leu2Δ0 met15Δ0 ura3Δ0 cmi7Δ::NatMx nup60Δ::KanMx* | This Study |
| Cmi7-GFP WT | *MAT*α *ade2-1 can1-100 his3-11,15 leu2-3,112 trp1-1 ura3-1 CMI7*-GFP::*TRP1* | This Study |
| Cmi7-GFP *mlp1*Δ | *MAT*α *ade2-1 can1-100 his3-11,15 leu2-3,112 trp1-1 ura3-1 mlp1Δ::URA3 CMI7*-GFP::*TRP1* | This Study |
| Cmi7-GFP *mlp2*Δ | *MAT*α *ade2-1 can1-100 his3-11,15 leu2-3,112 trp1-1 ura3-1 mlp2Δ::HIS3 CMI7*-GFP::*TRP1* | This Study |
| Cmi7-GFP *mlp1*Δ *mlp2*Δ | *MAT*α *ade2-1 can1-100 his3-11,15 leu2-3,112 trp1-1 ura3-1 mlp1Δ::URA3 mlp2Δ::HIS3 CMI7*-GFP::*TRP1* | This Study |
